# Virus Fusion Peptide-Conjugated LNPs Enhance mRNA Delivery by Reducing Endosomal Degradation

**DOI:** 10.64898/2026.12.09.772758

**Authors:** Anurag Sharma, Divaspati Tripathi, Shrikrushna Patil, Nagma Parveen

## Abstract

Lipid nanoparticles (LNPs) have emerged as promising non-viral platforms for nucleic acid delivery; however, their therapeutic potential remains limited by inefficient endosomal escape and subsequent lysosomal degradation. Viral fusion peptides (FPs), which naturally facilitate membrane fusion, offer an attractive strategy to overcome this barrier. Here, we report a novel approach to functionalize ionizable LNPs with two fusion peptides (FP1 and FP4) derived from the SARS-CoV-2 spike protein through chemical conjugation to cholesterol. This strategy enables surface functionalization of LNPs without requiring additional post-formulation modifications. The resulting FP-functionalized LNPs, encapsulating mRNA (∼1000 nt) encoding the fluorescent protein mCherry, exhibited high colloidal stability, a core–shell architecture, and enhanced mRNA delivery in model mammalian cell lines. Using complementary biophysical and fluorescence imaging approaches, including Förster resonance energy transfer (FRET), TIRF-based single-particle fusion assays, and live-cell microscopy, we investigated their membrane interactions and intracellular fate. Both FP1- and FP4-LNPs showed enhanced lipid mixing with model endosomal membranes at acidic pH, with FP4-LNPs exhibiting the highest fusogenic activity, even compared with TAT-LNPs. Live-cell imaging revealed enhanced cellular association, prolonged intracellular persistence, and limited colocalization with late endosomes. FP4-LNPs also promoted earlier mCherry expression, which correlated positively with intracellular lipidic signals. These findings suggest that cholesterol-conjugated viral FPs enhance cellular interactions and endosomal membrane engagement, potentially reducing endosomal degradation and facilitating cytosolic mRNA delivery and protein expression.

## Introduction

Clinical successes of lipid nanoparticles (LNPs) showcase the credentials of this non-viral gene delivery system for the development of nucleic acid therapy against genetic diseases, immunotherapy against cancer and autoimmune diseases^1–5^, and design vaccines against viruses^6–8^. These developments require to surpass some of the identified limitations of LNPs as gene delivery agent: (i) suboptimal biodistribution limiting specific organ targeting and (ii) poor endosomal escape limiting an effective gene delivery at the cellular level.

For example, the approved siRNA- and mRNA-LNP formulations accumulate in the Liver with a minimal presence in organs such as the Spleen, lymph nodes, Heart^9–11^. Above this, only 1–2% of cell internalized LNPs successfully release their payload into the cytosol, while the majority remain trapped within the endosomal pathway and are ultimately directed toward lysosomal degradation^12,13^. Affinity-moiety and Physicochemical targeting have been established by multiple groups^10,14–18^ to overcome the organ-targeting by post-functionalization with antibodies/anti-body fragments and by introducing novel/charged lipids. These functionalization and lipidic modifications can influence the cellular entry and eventually, endosomal escape^19,20^. Often, the post-functionalization of LNPs lowers the yield and increases heterogeneity, making physiochemical targeting an interesting choice.

Novel approaches can be adopted to hybridize these two types of targeting which is also potential to break the endosomal trapping barrier. Peptides are an attractive choice for such functionalization because of their smaller structure and ability for chemical conjugations with lipids or cholesterol. In 2024, Mitchell and colleagues^21^ demonstrated that peptide functionalization to overcome the blood–brain barrier and achieve targeted mRNA delivery to the brain. Over the years, different classes of peptides have been explored for nanomedicine, including receptor-targeting peptides^21,22^, cell-penetrating peptides (CPPs)^23,24^, and membrane-active or fusogenic peptides^25^. Another strategy for overcoming the endosomal barrier is to exploit the membrane-fusion mechanisms evolved by viruses. Viral fusion proteins and associated fusion peptides are naturally specialized for this process^26–28^. In this direction, a recent study by Meng et. al.,^25^ have provided compelling evidence for the potential of incorporating viral FPs into the core of LNPs (by mixing with mRNA) to promote interactions with endosomal membranes and enhance cytosolic mRNA release. They screened fusion peptide sequences of nine different viruses and find that the fusion peptide of influenza virus HA2 protein promotes endosomal membrane disruption, thereby enhancing cytosolic mRNA release and protein expression. Importantly, this strategy improved in vivo mRNA delivery and gene-editing outcomes in both the liver and lungs of model mice.

In this work, we formulated novel mRNA-LNPs composition by introducing two major fusion peptide (FP) sequences of SARS-CoV-2 spike protein. This is done by chemical conjugation of the FPs to cholesterol without any requirement of post-modifications yet enabling surface-functionalization of the LNPs. Therefore, our designed cholesterol-conjugated FP is a novel cholesterol which can be considered as a novel physicochemical targeting agent.

It is well reported that the S2 subunit (S1/S2 at 685/686) of SARS-CoV-2 spike protein responsible for the virus fusion requires priming by membrane proteases for effective fusion. The priming site (S2’) is at 815 (SK**R_815_**-**S_816_**FID)^29^. A short hydrophobic domain (816-909) from the priming sites is identified as the FP of the virus. A sub-domain (FP1, 816-835) within the FP has highly conserved LLF motif reported to be essential for fusion of coronaviruses. Another conserved sub-domain (FP4, 885–909) is shown to trigger membrane fusion alone. Both FP1 and FP4 sub-domains of the FP are critical in triggering and driving the SARS-CoV-2 fusion ^29^.

We formulated ionizable LNPs functionalized with viral fusion peptides (FP1 and FP4) and encapsulating mRNA (∼1000 nt) encoding the fluorescent protein mCherry. These peptide-functionalized LNPs demonstrated enhanced mCherry expression in mammalian cells. In vitro FRET and single-particle fusion assays using model endosomal membranes confirmed their enhanced fusogenic activity under acidic conditions. Live-cell fluorescence imaging further revealed prolonged intracellular persistence of these LNPs and limited colocalization with late endosomes. Collectively, these findings demonstrate that FP functionalization can substantially enhance cellular interactions and functional mRNA delivery while influencing the intracellular trafficking of LNPs. Based on these observations, we propose a novel mechanism in which improved endosomal stability of FP-functionalized LNPs facilitates more efficient mRNA delivery and subsequent protein expression.

## Results and Discussion

### SARS-CoV-2 fusion peptide-functionalized mRNA-LNPs

In the prefusion conformation of the S protein (PDB ID 6ZP2), FP1 form a short helix followed by a loop and the FP4 forms a very short helix followed by loop followed by another short helix (Figure 1A and data in Figure S1-B). FP1 contains multiple hydrophobic as well as three acidic (in red) and two basic (in blue) residues, whereas FP4 contains only one basic residue (arginine, R). The Kyte-Doolittle index of the FPs show that FP1 possesses substantially higher hydrophobicity than FP4 and HIV-1 trans-activator of transcription (TAT) peptide **(Figure 1B)**.

**Figure 1:**
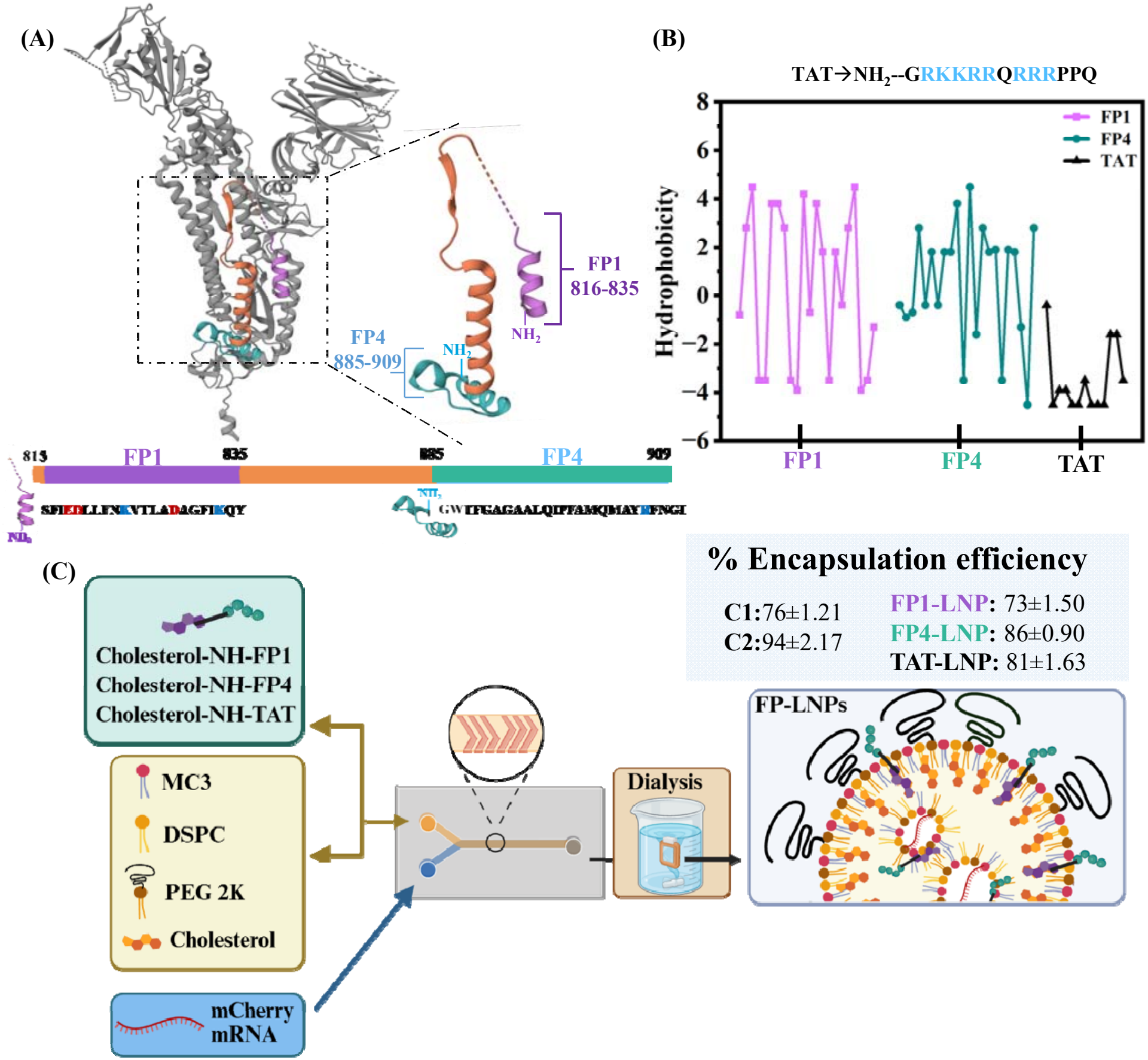
(A) Schematic illustration of the membrane interaction of SARS-CoV-2-derived fusion peptides FP1 and FP4, highlighting their acidic (in red) and basic (in blue) residues. (B) Kyte-Doolittle hydrophobicity analysis of FP1, FP4, and the HIV-1 TAT peptide (acidic and basic residues in red and blue, respectively) (C) Schematic representation of FP-LNP preparation via microfluidic mixing, followed by dialysis and buffer exchange, yielding stable FP-LNPs displaying surface-accessible fusion peptides for subsequent physicochemical and biological characterization.

The N-termini of FP1 and FP4 were conjugated to cholesterol through a cholesterol-succinate linker **(Experimental section 1.2)**, generating cholesterol-functionalized fusion peptides (Chol-FPs) before LNPs formulation (**Figure 1A-C**). As a control, we included the TAT peptide, one of the most extensively studied CPPs^30^, details in figure 1B.

To maintain clinical relevance and enable direct comparison with established LNP systems, we employed an Onpattro-inspired lipid composition consisting of the ionizable lipid DLin-MC3-DMA, DSPC, cholesterol, and DOPE-PEG2000 at a molar ratio of 50:10:38.5:1.5 **(Figure 1C and Experimental section 1.3).** The formulations were categorized as C1-LNP, C2-LNP, FP-LNP, and TAT-LNP representing MC3, MC3+ 10 mol% DOTAP, and MC3+10 mol% DOTAP+ 2 mol% FP, and MC3+ 10 mol% DOTAP+ 2 mol% TAT, respectively (Table 1). DOTAP (10 mol%) was incorporated to improve the membrane attachment of MC3-based LNPs as it was particularly critical for the live cell imaging studies (**discussed further**). C1-LNP, C2-LNP and TAT-LNP serve as control formulations. Defined fractions of cholesterol were substituted with Chol-FPs, resulting in FP-LNP formulations containing 2 mol% peptide while preserving the overall lipid composition.

**Table 1:** Composition, size, surface charge, % lipid mixing, % transfection and % mRNA encapsulation by the peptide-functionalized LNPs.

| **Composition** | **Z-Avg.(nm)** | **PDI** | **ZETA (mV) (PBS)** | **% lipid mixing (FRET assay)** | **% mCherry expression efficiency** | % mRNA Encapsulation efficiency |
|---|---|---|---|---|---|---|
| **C1-LNP** | 134 | 0.2±0.024 | 4.80±1.35 | 15±2.2 | 52± 1.4 | 76±1.21 |
| **C2-LNP** | 170 | 0.3±0.011 | 25±0.65 | 34±4.16 | 62±2.5 | 94±2.17 |
| **FP1-LNP** | 152 | 0.4±0. 045 | 2.2±0.3 | 27±6.6 | 95±1.5 | 73±1.50 |
| **FP4-LNP** | 140 | 0.12±0.050 | 16.9±3.07 | 80±9.6 | 97±2.4 | 86±0.90 |
| **TAT-LNP** | 185 | 0.24±0.030 | 15.1±2.1 | 64±5.7 | 85±3.2 | 81±1.63 |

All LNPs were prepared using a home-assembled microfluidic mixing platform (Experimental section 1.3). The formulated LNP suspension was dialyzed against phosphate-buffered saline (PBS, pH 7.4) to remove ethanol and exchange the formulation buffer prior to physicochemical characterization and biological evaluation.

### Physicochemical characterization of peptide-conjugated LNPs

All formulated LNPs are fairly monodispersed (polydispersity index, PDI of 0.1-0.2 except for FP1-LNPs), see DLS size distribution in Figure S1A. The hydrodynamic diameter of the FP-LNPs is slightly larger (140-165 nm) than the control C1-LNPs (120-140 nm) but comparable to C2-LNPs, see Figure 2A. Also, the diameter of FP-LNPs increases from 140 to 165 nm with increasing the chol-FP content from 2-16 mol% (Figure 2B). This is an indication of successful incorporation of chol-FP in FP-LNPs, most likely, in their shell as supported by circular dichroism spectra (Figure S1B). Compositions with 2 mol% peptide show the best colloidal stability over time and were used in subsequent experiments.

**Figure 2.**
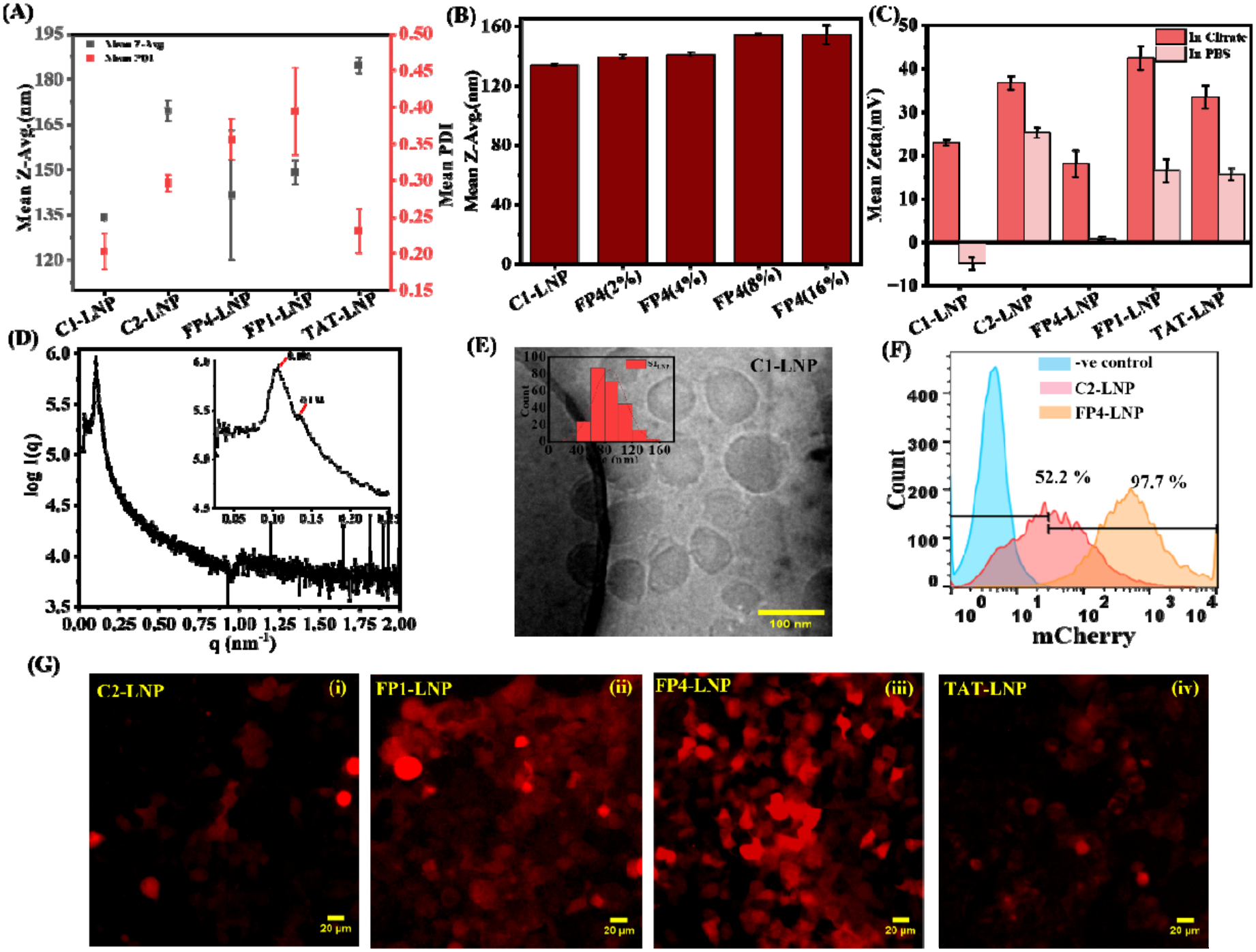
(A) Mean hydrodynamic diameter (Z-average) and corresponding polydispersity index (PDI) of LNPs. (B) Mean hydrodynamic diameter of FP-LNPs formulated with different mol% of peptide, compared with the C1-LNP control. (C) Mean zeta potential of LNPs dissolved in citrate and PBS buffer. Data presented as mean ± SD (n = 3), (D) SAXS profile of C1-LNPs (E) Representative cryogenic transmission electron microscopy (cryo-TEM) image of C1-LNPs and diameter distribution in inset. Transfection data: (G) Representative fluorescence micrographs (i-iv) and (F) Distribution of mCherry signal per single cell (flow cytometry signal) of HEK293T cells 24 h after transfection upon addition of indicated mRNA-LNPs. Percentage of cells with mCherry signal in indicated for flow cytometry data. Untreated cells served as negative control.

Small angle x-ray scattering (SAXS) profile of C1-LNPs show a clear scattering peak at q ≈ 0.106 nm⁻¹ corresponding to a characteristic length scale (*d*) of approximately 59.3 nm as *d = 2π/q*., see Figure 2D. A weaker shoulder was also observed at q ≈ 0.134 nm^-1^, corresponding to a characteristic length scale of approximately 46.9 nm (Figure 2D, inset) ^31^ ^32^. Cryo-EM images confirm that the LNPs are spherical or quasi-spherical, have solid core, and are of diameter 80-120 nm^31,33,34^ (Figure 2E).

All LNPs assembled in a citrate buffer (pH 4) are cationic with a zeta potential of 20-40 mV (**Figure 2C**) and have mRNA encapsulation efficiency of 80-90% except for C1 and FP1-LNPs (**Figure S1**). The C1-LNPs clearly show reversal of the surface charge with buffer (citrate versus PBS), indicating an abundance of MC3 lipids on the surface of the LNPs (LNP shell). In contrast, C2-LNPs, which contain 10 mol% DOTAP, retained a positive zeta potential under both buffer conditions, measuring approximately +40 mV in citrate buffer and +25 mV in PBS. The persistence of a positive surface charge at physiological pH suggests significant surface presentation of the permanently cationic DOTAP lipid on C2-LNP. FP1-LNPs exhibit a pH-dependent change in zeta potential; however, their surface charge is nearly neutral in PBS (approximately +2 mV) as shown in **figure 2C**. This marked reduction is likely due to (i) the net negative charge (−1) of the FP1 peptide at physiological pH, which partially offsets the positive surface charge despite the presence of cationic lipids and/or (ii) cationic DOTAP lipids of FP1-LNPs better engaged in mRNA complexation, restricting their surface presentation. Interestingly, FP4-, and TAT-LNPs contain permanent positive charge from DOTAP (as in C2-LNP) and/or from the peptides (+1 charge). Interestingly, the increase in zeta potential upon the pH change is much higher (by 25 mV) for FP4-LNPs compared the control LNPs (TAT and C2) although TAT has a greater number of basic residues (positive charge), see **Figure 2C**.

Together, the peptide-conjugated LNPs, i.e., FP1-, FP4-, and TAT-LNPs (i) effectively encapsulate mRNA of a reporter gene (mCherry) displaying a core-shell like structure, (ii) are of diameter 120-180 nm which is ideal for cellular uptake and endocytosis^35^, (ii) have positive surface charged at acidic pH which is desirable for endosomal fusion^36^, and (iv) show adequate colloidal stability (up to 1-3 months).

### Functionality of peptide-conjugated LNPs

Transfection efficiency measured by the expression level of mCherry (fluorescence signal of the fluorescent protein) in adhered mammalian cell lines was evaluated to confirm the functionality of the mRNA-encapsulated LNPs. FP1-LNP and FP4-LNP exhibited the highest transfection efficiencies (> 80-90% of cells) in HEK293T cells as visible in fluorescence micrographs (Figure 2G). This is further validated by flow cytometry data (Figure 2F) showing a broader and higher fluorescence signal per cell associated with 80% cell viability (Figure S1) and 92-97% of the viable cells show mCherry signal. These transfection data confirm that the FP-LNPs show high transfection efficiency, hence, desirable candidates for an improved mRNA delivery.

### In-vitro Fusion dynamics of peptide-conjugated LNPs

We performed lipid mixing and fusion assays for quantitative evaluations of the lipid mixing extent and fusion kinetics of our formulated FP-LNPs. We^37^ and others^38–42^ have shown that these in-vitro data correlate with transfection and live-cell endosomal escape data. A Froster resonance energy transfer (FRET) assay was utilized to determine the lipid mixing between LNPs and model endosomes. For this, we used 10 mol% POPS vesicles-labelled with a FRET pair (DiO-DiI) as model endosomes (**Experimental section 1.6**). FRET spectra at different molar ratio of the POPS vesicle to FP4-LNP show that addition of the LNPs to the solution of model endosomes reduces the non-radiative energy transfer from DiO to DiI (Figure 3A). This means an increased separation between the FRET-pair fluorophores (tethered to lipid membrane), which in turn indicates lipid mixing between the POPS vesicle and FP4-LNP. Similarly, we recorded FRET spectra for all LNP compositions (Figure S2).

**Figure 3.**
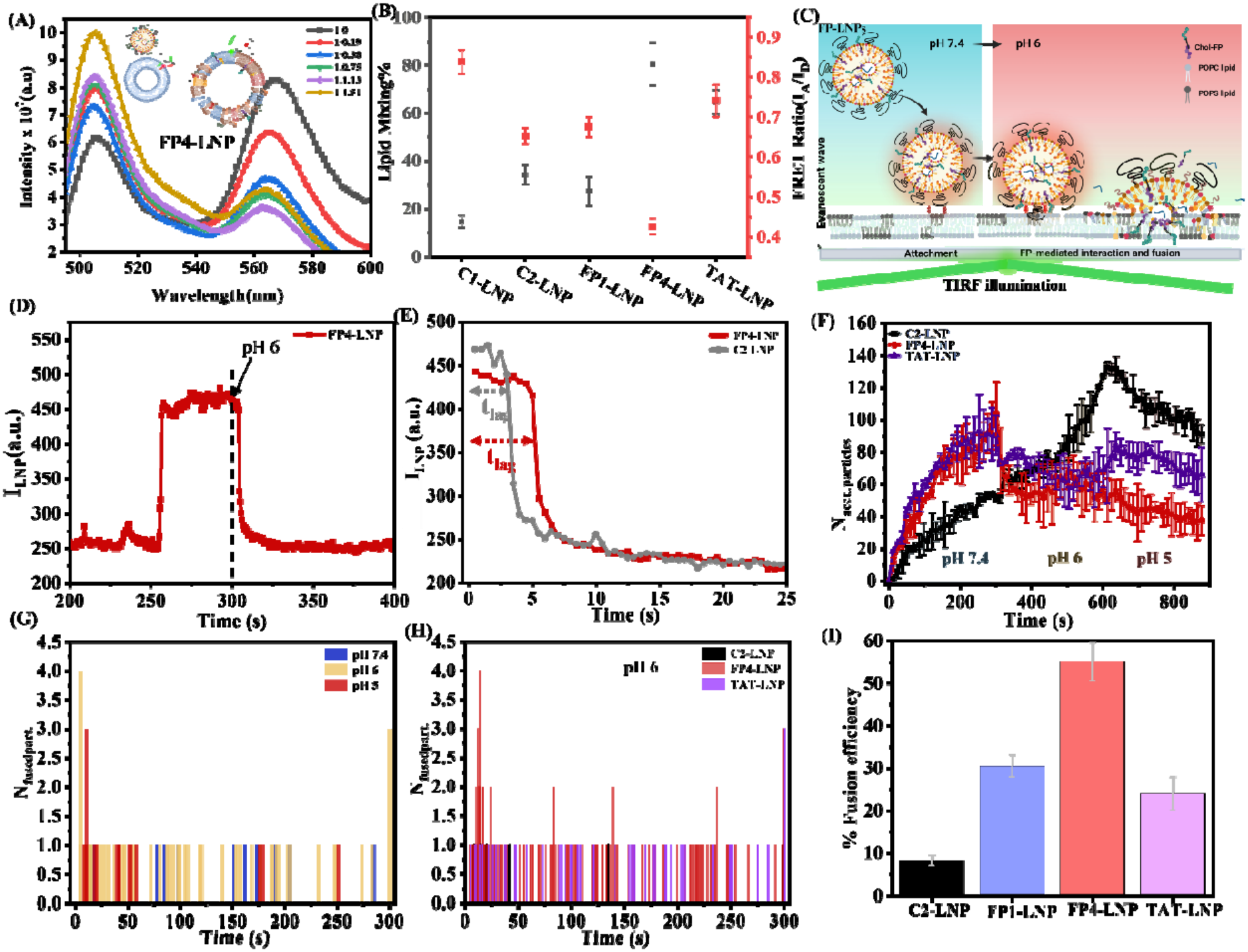
In-vitro fusion of LNPs in the bulk-phase and at the membrane interface. (A) Fluorescence spectra of FRET POPS vesicles (DiO-DiI labelled) mixed with FP4-LNP (non-fluorescent) at different mol% ratio (in legend). Peak at ∼510 is for donor (DiO) and peak at ∼570 is for acceptor (DiI). (B) FRET ratio (I_A_/I_D_) and %lipid mixing of the LNPs mixed with POPS vesicles at about 1:1.5 molar ratio (POPS:LNP). Data are presented as mean ± SD (n = 3), (C) Schematic representation of the experimental design for investigating LNP fusion on SLBs at the single-particle level using TIRF microscopy. (D) Temporal changes in the fluorescence intensity of a single LNP (labelled with Liss-Rh-PE dye) on a SLB imaged with a TIRF microscope. The time of pH change is indicated. (E) Fluorescence intensity traces of a single C2- and FP4-particle at pH 6 for comparison of their lag-time and fusion kinetics (intensity decay). (F) Temporal changes in the accumulated number of LNPs, N_accu.particles_ on SLBs at pH 7.4, 6 and 5. (G)Number of fused LNP at each frame, N_fused_ for FP4-LNPs at different pH. Data of other LNPs are listed in Table 1. (H) N_fused_ for C2, FP4 and TAT-LNP at pH 6. The timescale is adjusted to zero at the moment pH is lowered. (I) Fusion efficiency of the LNP compositions at 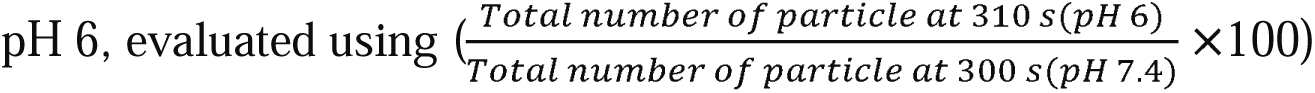

We calculated the FRET ratio (I_A_/I_D_) and lipid mixing ratio^38,43–47^ (**Equation 1 in the experimental section 1.6**) from these spectra, see **Figure 3B and Figure S2F**. The order of the FRET ratio for the LNPs is: FP4-LNP < FP1-LNP ∼ C2-LNP <TAT-LNP < C1-LNP. The order for %lipid mixing for LNPs is: FP4-LNP > TAT-LNP > FP1-LNP ∼ C2-LNP > C1 LNP. These data confirm that FP4-LNPs have the highest lipid-mixing capacity with model membranes in the bulk phase. While FP1-, TAT-, and C2-LNP show somewhat comparable lipid mixing extent. This result also indicates that the inclusion of 10 mol% DOTAP in the conventional MC3-LNP composition (C1-LNP vs. C2-LNP) can enhance its lipid mixing extent.

We chose C2-LNPs over C1-LNPs as the control formulation for subsequent experiments because C2-LNPs exhibit higher extent of lipid mixing as per our FRET data. Also, we find that the added 10 mol% DOTAP of peptide-conjugated LNP formulations enables sufficient attachment events, critical for an improved single particle tracking on SLBs and in live cell experiments.

Furthermore, we traced the fusion kinetics of the LNPs at the membrane interface by imaging fluorescently labelled LNPs adsorbed to a supported lipid bilayer (POPC:bSM:Chol:POPS SLB) using a TIRF microscope as shown in the schematic diagram in figure 3C (**Experimental section 1.7-1.9**). Fluorescence intensity traces of single lipid particles within TIRF illumination depth (about 300 nm) were analyzed from the recorded time-lapse TIRF micrographs^37^ (Video 1).

The intensity trace of a single FP4-particle in Figure 3D shows the particle’s attachment time on an SLB, followed by a steady fluorescence signal until 300 s, when the pH is lowered to 6, triggering fusion of the attached particle (intensity decay). The lag-time (t_lag_) between the pH change and intensity drop is highlighted including the intensity decay kinetics of a C2- and FP4-particle in Figure 3E. We find that t_lag_ distribution and the fusion rate (from the intensity decay kinetics) of our LNP compositions are similar (Figure S3). A major difference across the compositions is observed in the number of fusion events. Therefore, we determined the accumulated number of particles (*N_accu.part_*.) on a SLB and the number of fused particles at each frame (N_fused_)^37^.

The *N_accu.part_*. versus time plot expresses the cumulative effect of particle attachment and fusion events (Figure 3F). Number of fusion events increases as the pH of the medium is lowered, particularly for peptide-conjugated LNPs. This in turn leads to the drop/decrease in the *N_accu.part_*. of FP1-, FP4-, and TAT-LNPs at pH 6 and 5 (Figures 3F and S3B). Control LNPs (C1 and C2) have fewer fusion events than attachment events even at acidic pH, resulting in a steady rise in the *N_accu.part_*. The initial slope of *N_accu.part_* at pH 7.4 dominated by the attachment kinetics of the LNPs shows interesting features. The order of the initial slope is FP4-LNP ∼TAT-LNP > FP1-LNP > C2-LNP > C1-LNP. This means the attachment of FP-LNPs is specific and not solely governed by electrostatic interactions (with the SLB) as the particles are either near-neutral or have a zeta potential less than that of C2-LNP (see Figure 2C).

The N_fused_ data confirm a significant increase of the fusion events as pH decreases from 7.4 to 6 but only a moderate change is observed with further decrease in pH (Figure 3G and FigureS4). Among the LNP compositions, FP4-particles display the highest fusion events and the order of fusion efficiency calculated in terms of number% at pH 6 is FP4-LNP ≥ FP1-LNP ≈ TAT-LNP > C2-LNP > C1-LNP (Figure 3I).

The enhanced fusogenecity of FP-LNPs to curved and planar model membranes (POPS vesicles and endosome-mimicking SLBs) is consistent with their superior transfection efficiencies (**Figures 2F-G**), highlighting the critical role of FP-mediated membrane fusion in promoting efficient intracellular mRNA delivery. Consistent with our findings, Epand *et al*^48,49^ mechanistically demonstrated that viral FPs reduce the bilayer-to-H_II_ phase transition temperature (T_H_) by inducing negative membrane curvature, thereby lowering the energetic barrier to membrane fusion and promoting the formation of H_II_-prone membrane structures required for efficient membrane fusion.

### LNPs stability and mRNA-encoded protein expression with cellular imaging

We performed dual-color live cell imaging upon transfection of HEK293T cells with LNPs tagged with TopFluor-PC lipid and encapsulating mCherry mRNA. TopFluor-PC (green fluorescent) marks LNPs to identify cellular attachment, cytoplasmic localization, and LNP fusion (decrease or change of TopFluor-PC signal). Successful cytosolic delivery of mRNA followed by translation lead to mCherry protein expression (red fluorescent). We imaged a cell plate from 0.08 to 42 hours of post-transfection at equivalent time-gaps. We find that light exposure and room temperature conditions slow down the protein expression as otherwise an undisturbed system exhibits mCherry expression by 4-6 hr.

We detected sufficient signal of C2-LNPs and peptide-LNPs (in green channel) at about 2 hours of post-transfection, but it is delayed for C1-LNP (6-8 hours of post-transfection). The fluorescence signal of peptide-LNPs is faint and homogeneous at 2 hr, brightens within 4-6 hours, and most cells exhibit bright green fluorescence including distinct puncta by 8 hours of post-transfection (Figures 4A-B and Figure S5B). The green lipidic signal is visible for a fairly long time-window for peptide-conjugated LNPs.

**Figure 4.**
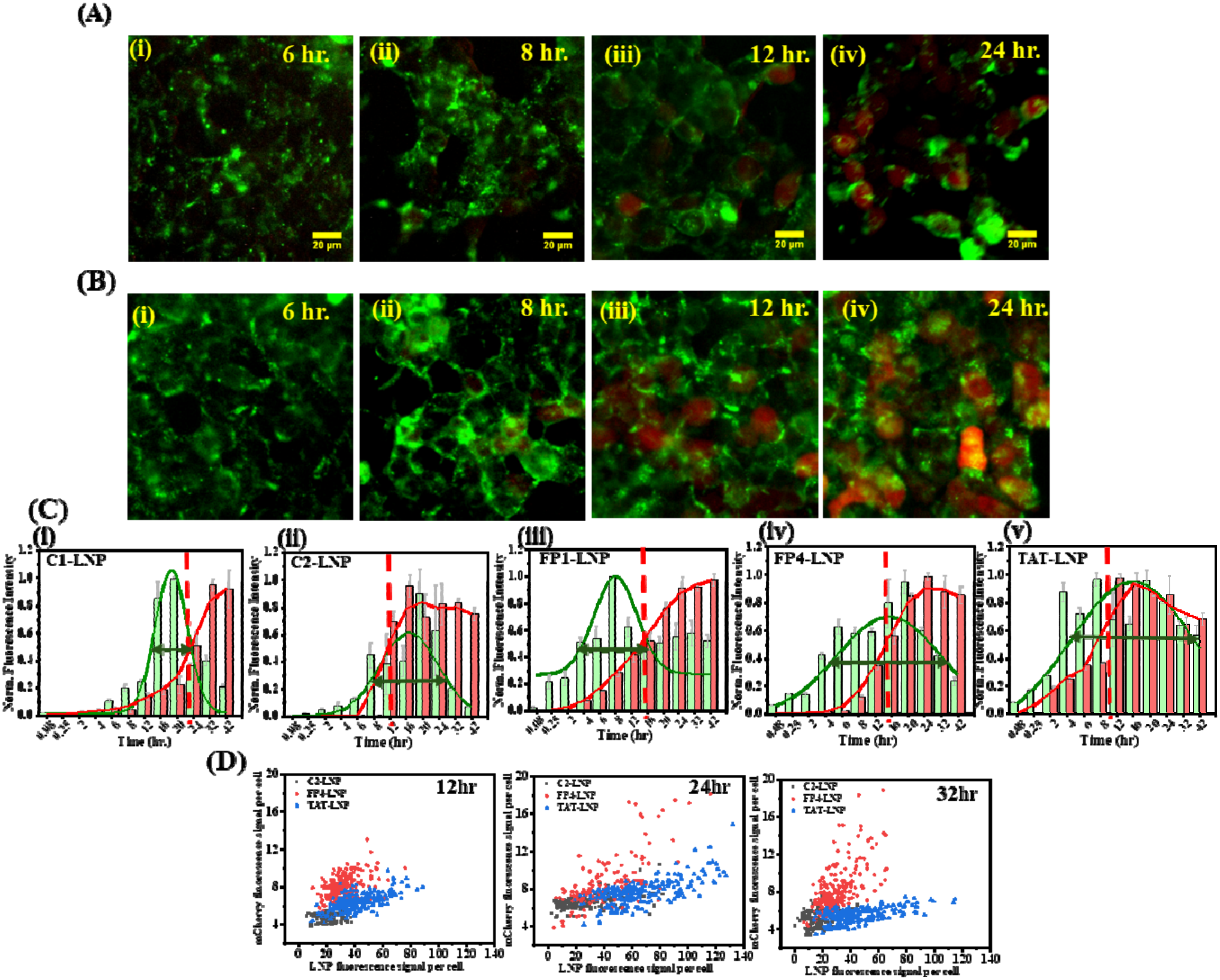
Dual-color fluorescence micrographs of HEK293T at indicated hours of post-transfection (i-iv) with (A) C2-LNPs and (B) FP4-LNPs. Green and red signals are from TopFluor-PC (LNP) and mCherry (translated mRNA), respectively. Each micrograph is 75×75 μm^2^. Data of other compositions are in Figure S5. (C) Normalized fluorescence intensity of lipid and mCherry at different hours of post-transfection. Areas with similar cellular confluency (as per brightfield images) were chosen for the intensity analysis. The onset time, t_on_ of mCherry expression (red dotted line) and *t_stability_*, stability of LNPs (green arrow) are indicated. t_on_ is the time at which 50% of the saturated red signal and *t_stability_* is the FWHM of the bell-shaped curve of green signal. (D) Fluorescence intensity of TopFluor-PC and mCherry per single cell for the given LNP composition at the indicated hour of post-transfection. LNPs have comparable mRNA %encapsulation and similar lipidic labelling (same mol% TopFluor-PC).

The mCherry signal (red channel) is significantly higher and appears (onset time, *t_on_*) much earlier for peptide-LNPs and eventually reaches a plateau (slightly declines for TAT-LNP), indicating stable protein expression (Figures 4C and Figure S5C). The order of *t_on_* is TAT-LNP < FP1-LNP ∼ FP4-LNP ∼ C2-LNP < C1-LNP. This means the FP-LNPs and TAT-LNPs can rapidly and effectively deliver the mRNA in the cytosol and exhibit significant lipidic signal for a relatively long duration (indicated with *t_stability_*). Fusion and/or degradation of LNPs in endosomes are expected to reduce the green signal because of lateral distributions of the lipids in endosomes and cytosols. This is the case for C1-LNPs (*t_stability_* of ∼16 hrs, indicated in Figure 4C). The prolonged lipidic signal of FP4- and TAT-LNPs (*t_stability_* ∼28 hr) including an effective protein translation indicates that these formulations can sustain in the acidic environment of endosomes. This in turn reduces their cytosolic degradation and increases the chance of mRNA delivery even at late hours. A phenomenon that is hardly discussed while describing endosomal trapping and fusion of LNPs.

Further, we evaluated the fluorescence signals of single cells and correlated the green and red signals for each cell. We find a positive correlation between the LNPs (lipidic) and mCherry signal, i.e., higher the lipidic signal greater the transfection and the extent of this signal correlation differs with LNP composition and transfection time (Figure 4D). C2-LNPs are associated with a relatively low correlation at different hours. The positive correlation for FP4-LNPs increases with time, meaning stability of the LNPs (lipidic signal) is directly associated with higher transfection (increased or stable mCherry signal).

We also find that TAT-LNPs show lower signal correlation than that of FP4-LNPs, particularly, at late hours although the onset of the transfection is the earliest (mCherry signal at∼4 h, Figure 4C-v) for TAT-LNPs. A closer look reveals (Figure S5) that the mCherry signal is uneven with a pronounced signal around the cell periphery and cells death at 24 and onwards.

TAT-particles may fuse at the plasma membrane because of the membrane-penetrating property of TAT-peptide, escaping the endosomal pathway of entry and causing an early mCherry expression at the membrane periphery. This can affect the cell surface integrity and thereby, cells viability. This means rapid or early fusion of TAT-LNPs may not necessarily result in efficient cytosolic mRNA delivery. Our kinetic data reveal that FPs, particularly, FP4 enable relatively early and efficient gene delivery without compromising cell viability.

### Confocal live cell imaging of the peptide-conjugated LNPs

We recorded real time confocal images of live cells at different hours of post-transfection. TopFluor-PC lipid was used to mark the LNPs (in green). The cells were stained with LysoTracker Deep Red (in red) to label late endosomes/lysosomes (pH ∼4.5–5.5) and Hoechst to label the nuclei (in blue).

A majority of the LNPs are at the cell surface or the periphery of the plasma membrane including a few particles inside the cells at 15 min post-transfection (Figures 5A and B). The confocal signal of the particles is distributed over ∼3×3 pixels (intensity profile in Figure S7). The FP4-particles are densely distributed, appearing as clusters, while the C2-particles are evenly distributed around the cell surface.

**Figure 5.**
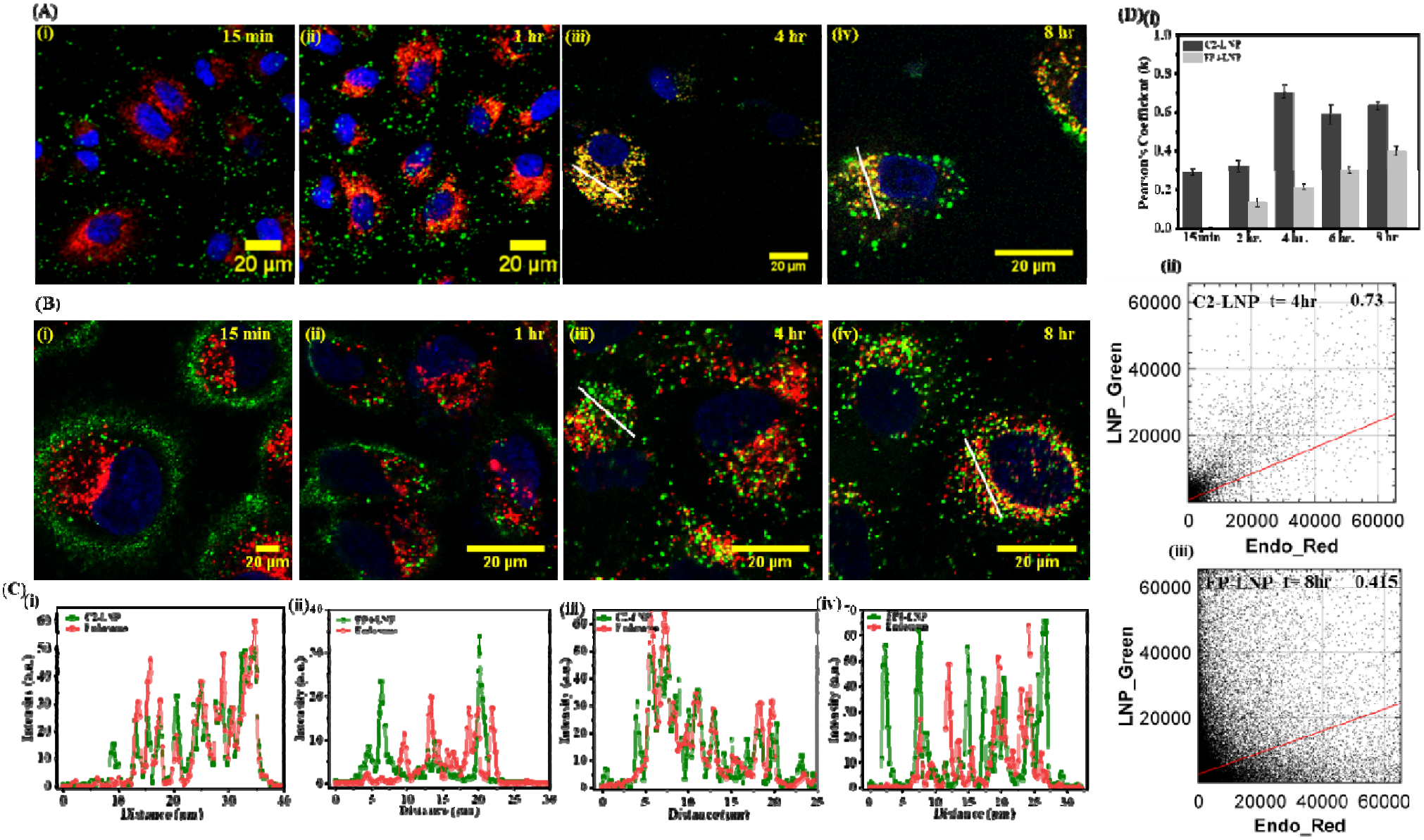
Endosomal colocalization of LNPs in live cells. Confocal fluorescence micrographs of A549 cells (stronger adherence and less affected by light exposure) transfected with A) C2-LNPs and B) FP4-LNPs. TopFlourPC marks LNPs (green), LysoTracker Deep dye labels late endosomes/lysosomes (red), and Hoechst stains the nuclei of cells (blue). Indicated minutes/hours are post-transfection time. (C) Line-intensity plots at 4- and 8-hours post-transfection. Corresponding lines are indicated in Fig. 5A and B-iii and iv. (D) Pearson’s coefficient (*k*) presenting the colocalization of green and red channel signal for C2- and FP4-LNPs. The respective pixelwise signal over an imaging area of 88×88 μm² of similar cellular confluency are shown (ii-iii).

At 1 hour, more C2-particles are distributed in the cytosol and cell surface. Clusters of FP4-particles remain visible at the periphery of the cell surface including multiple cytosolic particles at 1 hour of post-transfection. We noticed that the confocal signal of the cytosolic FP4-particles is distributed over a larger number of pixels (about 5×5 pixels) and thereby, a higher integrated intensity per FP4-particle (Figure S7). Confinement of LNPs in endosomes and hemifusion or lipid mixing with endosomal membrane (dequenching of TopFluor-PC) might have caused the increased localized signal in the cytosol.

At ∼4 hr, both C2- and FP4-particles are primarily distributed in the cytosol as intense blobs. FP4-particles rarely colocalize with late endosomes but C2-particles show high colocalization. At later hours, the endosomal colocalization moderately decreases for C2-particles and increases for FP4-particles (see images at ∼8 hr). These observed colocalizations are not accidental or due to crowding, as they persist with time in the recorded live confocal images (Video 2) and are validated with line intensity plots (Figure 5C) and pixel intensity correlation (Figure 5D). The pixel intensity correlation (Pearson’s coefficient) is as high as ∼ 0.7 for C2-LNPs but well below 0.5 for FP4-LNPs even at 8 hrs post-transfection. These confocal images with an improved spatial resolution (compared to wide-field images) and endosomal colocalization data indicate fewer and delayed trapping of FP4-particles in late endosomes.

Our wide-field data reveal FP4-particles are stable in the cytosol for longer hours and the confocal imaging confirms a reduced/delayed trapping of the particles in late endosomes/lysosomes. Together, these findings indicate that FP4-particles are likely to stay confined in early endosomes and show a reduced lysosomal degradation, which in turn, increases probability of endosomal fusion and thereby, mRNA delivery.

## Conclusions

We have successfully formulated viral fusion peptide (FP)-conjugated ionizable LNPs encapsulating approximately 1000-nt mRNA encoding the mCherry protein. The peptides, FP1 and FP2, derived from the SARS-CoV-2 fusion protein, were functionalized with cholesterol to obtain FP1-chol and FP4-chol, respectively. Particle size, zeta potential, and CD spectroscopy data collectively indicate the presence of these functionalized peptides at the LNP surface. The formulated FP-conjugated LNPs exhibit high colloidal stability, a core–shell architecture, and efficient mRNA delivery, as demonstrated by mCherry expression in model mammalian cell lines. Beyond developing and physicochemically characterizing these novel formulations, we investigated their underlying mRNA delivery mechanisms by combining in vitro FRET assays, TIRF-based single-particle fusion assays, and live-cell temporal imaging using wide-field and confocal microscopy.

Bulk FRET and TIRF imaging data reveal that both FP1- and FP4-functionalized LNPs exhibit enhanced lipid mixing with model endosomal membranes compared with non-functionalized ionizable LNPs. The calculated FRET ratios, percentage of lipid mixing, and percentage of fused particles at acidic pH collectively demonstrate that FP4-LNPs exhibit the highest fusogenic activity, even compared with LNPs functionalized with the cell-penetrating peptide TAT.

Temporal monitoring of the lipidic signal (originating from the LNPs) and mCherry fluorescence (reflecting the translation of encapsulated mRNA) revealed that FP-functionalized LNPs, particularly FP4-LNPs, promote earlier protein expression onset (t_on_) and maintain a detectable intracellular lipidic signal for a relatively prolonged period (t_stability_). Furthermore, the lipidic and mCherry fluorescence intensities measured at the single-cell level exhibit a strong positive correlation, suggesting that greater intracellular accumulation or persistence of LNP-associated lipidic signals is associated with enhanced protein expression. These observations prompted us to investigate the subcellular localization of the LNPs at the plasma membrane and within the cytosol. Live-cell confocal microscopy revealed that FP4-LNPs exhibit enhanced cell-surface association, forming densely distributed clusters, while showing relatively weak colocalization with late endosomes. These findings suggest that FP functionalization enhances LNP attachment to the cell surface and cellular uptake while potentially reducing their degradation under acidic endosomal conditions.

Importantly, the enhanced stability of FP-functionalized LNPs within the endosomal environment may facilitate membrane fusion and subsequent mRNA release into the cytosol, thereby promoting earlier and sustained protein expression. Time-dependent live-cell confocal imaging further revealed delayed colocalization of FP4-LNPs with late endosomes. This observation raises the possibility that FP4 functionalization may also influence endosomal maturation and trafficking, a mechanism that warrants further investigation.

## Experimental section

### 1.1 Materials

Dulbecco’s modified Eagle’s medium (DMEM, High D-Glucose, L-Glutamine, Sodium pyruvate; Gibco), Fetal bovine serum (FBS; Gibco), 1 % penicillin-streptomycin (PenStrep, 100 units/mL; Gibco,), Trypsin-EDTA (0.05 %–0.02 %(w/v), Gibco). D-Lin-MC3-DMA (MC3), 1,2-dioleoyl-3-trimethylammonium-propane (DOTAP), 1,2-dioleoyl-*sn*-glycero-3-phosphoethanolamine-N-[methoxy(polyethylene glycol)- 2000] (DOPE-PEG2000), 1-palmitoyl-2-oleoyl-*sn*-glycero-3-phosphocholine (POPC), brain sphingomyelin (bSM), cholesterol, 1-palmitoyl-2-oleoyl-*sn*-glycero-3-phospho-L-serine (POPS), 1,2-dioleoyl-*sn*-glycero-3-phosphoethanolamine-N-(lissamine rhodamine B sulfonyl), TopFluor PC, 3,3′-Dioctadecyloxacarbocyanine perchlorate (DiO-C_18_) and 1,1′-dioctadecyl-3,3,3′,3′-tetramethylindocarbocyanine perchlorate (DiI-C_18_) were purchased from Sigma Aldrich (Merck India) in lyophilized powder form. All lipids were dissolved in chloroform/methanol (2:1 ratio) mixture in glass vials and stored at -20 **°**C. mCherry mRNA was purchased from LantRNA, Sweden, of size 1020 nt, having a cap 1 analog with no modified bases stored at -80°C.

### 1.2. Synthesis of Chol-FP

The N-terminal cholesterol-conjugated SARS-CoV-2 fusion peptides (FPs), Chol-FP1, Chol-FP4, and TAT-LNP (control peptide-conjugated LNPs) were custom synthesized and purified by BioChain Incorporated, India. Cholesterol was covalently attached to the N-terminus of each peptide through a cholesterol succinate linker, while the peptide sequences remained identical to the native FP1, FP4 and TAT regions. The peptides were supplied with a purity of >70%, as confirmed by analytical HPLC and mass spectrometry provided by the manufacturer. Lyophilized peptides were dissolved in or DMSO at 10 mg/ml concentration, to prepare stock solutions and stored at −20 °C until use for LNP formulation.

### 1.3. LNPs formulation with microfluidic mixing

**A** herringbone staggered microchannel channel (600 μm in width, 100 μm height) purchased from Darwin’s microfluidics (Germany) was used for LNP formulations. Two separate syringe pumps (Darwin’s microfluidics, Germany) equipped with 3 ml syringes for the aqueous and lipidic phases were coupled with the microfluidic channel using via PTFE tubes (0.8 mm ID, 1.2 OD).

The lipid phase (Channel 1) consisted of all lipid components, including the ionizable lipid, helper lipid, cholesterol, PEG-lipid, and the Chol-FP, dissolved in ethanol at the desired molar ratios (50:10:38.5:1.5). The aqueous phase (Channel 2) contained mCherry mRNA dissolved in 25 mM citrate buffer (pH 4.0). The lipid phase was mixed (at flow rate ratio of 5:1) with mCherry mRNA at an ionizable lipid-to-mRNA weight ratio of 10:1, corresponding to an N (amine of lipids) to P (phosphate of nucleic acid) molar ratio of approximately 6:1 **(Figure 1C)**. In this setup, 1 mg of total lipid and 47-55 μg of mRNA were needed. The LNPs were subsequently dialyzed against PBS (pH 7.4) to remove residual ethanol using dialysis cassettes with a molecular weight cutoff (MWCO) of 10 kDa (Thermo Fisher Scientific).

### 1.4 mRNA %encapsulation

The encapsulation efficiency of mRNA in LNPs was determined using the Quant-iT™ RiboGreen RNA assay. LNP samples were treated with RiboGreen reagent in the presence and absence of Triton X-100. Fluorescence intensity was measured using a BioTek (Agilent) imaging reader with excitation at 480/10 nm and emission at 520/10 nm. RNA concentrations were determined by serial dilution of standard RNA. The encapsulation efficiency was calculated by

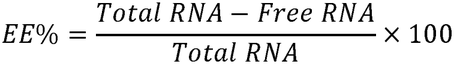

### 1.5 Physical Characterization

**i) DLS:** The hydrodynamic radius, polydispersity index (PDI), and zeta potential were measured using Zeta Sizer Pro-ZSU5800 (Malvern Panalytical Ltd., UK). 1.5 mL of a 30 μg/mL LNP sample, diluted in nuclease-free water, was used in a quartz cuvette (volume: 3.5 mL). Measurement was taken at 173° backscattering using 631 nm laser. The refractive index was taken as 1.45 at room temperature 25°C. The size was determined using the Einstein-Stokes equation.

**ii) Cryo-TEM:** LNP samples were prepared at a final concentration of around 5-8 mg/ml. A small volume of LNP 5-10 μL was applied to the carbon-coated copper grid. Cryo-TEM imaging was performed using an FEI-Tecnai G2 12 Twin transmission electron microscope (Thermo Fisher Scientific) operated at 120 kV with a LaB filament as the electron source.

**iii) SAXS:** The structural characteristics of LNP were analyzed using a SAXS Point 5.0 instrument (Anton Paar GmbH, Austria), equipped with a Primux 100 micro focus Cu X-ray source (λ = 1.5418 Å) and ASTIX scatterless beam optics. Samples were measured using a multi-liquid sample holder at approximately 301.2 K (28 °C). Scattering patterns were recorded using a 2D HPC EIGER2 R 1M detector at a sample-to-detector distance of 1599.2 mm. For each sample, 10 frames were acquired with an exposure time of 3 s per frame (total acquisition time: 30 s). The detector pixel size was 75 × 75 µm². Data were processed using SAXSdrive and SAXS analysis software to obtain scattering intensity profiles as a function of the scattering vector (q).

### 1.6 FRET Experiments

Source FRET Vesicles were created at a concentration of 2 mg/ml using the lipid hydration and extrusion method, as described earlier^37^. The lipids including POPC:bSM:Chol:POPS:DiO(donor):DiI(acceptor)were combined in a molar ratio of 70:4:14:10:1:1 (ζ = −27.4 ± 1.2 mV).

For fluorescence measurements, 10 μL of FRET vesicles (constant concentration at 4.4 x 10^-4^ molar) were mixed with different ratio of unlabelled LNPs followed by the 10-min sonication (bath sonicator, Labman), frequency 40 kHz, ultrasonic power 200 W) for each ratio at 25°C. Then, fluorescence spectra were taken using the Horiba Scientific spectrofluorometer at donor excitation wavelength of 488 nm, and the emission was scanned between 495 and 600 nm. 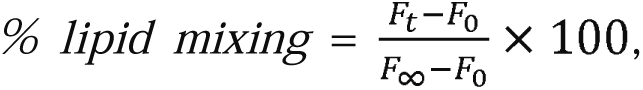 where *F_t_*, *F_O_* and *F_∞_* represents the fluorescence intensity of acceptor at 1:1.51, 1:0 molar ratio (or volume ration of 1:8 and 1:0) and after treating FRET vesicles with 1% TX-100, respectively.

### 1.7 Vesicles for SLB-formation

Labelled and unlabeled vesicles were prepared by mixing POPC:bSM:Chol:POPS:TopFluorPC lipids in 69.5:5:15:10:0.5 mol% and POPC:bSM:Chol:POPS lipids in 70:5:15:10 mol% ratio, respectively. Vesicles were made by forming a thin lipid film followed by hydration in PBS and then by extruding 21 times through 100 nm pore size filter using Avanti polar lipids mini extruder (USA). Final vesicles stock concentration was 1 mg/ml and stored at 4 **°**C.

### 1.8 SLB formation

The supported lipid bilayer (SLB) was formed using our previously established protocol^37^. Briefly, Unlabelled and TopFluor-PC-labelled vesicles were mixed at a 99.4:0.6 (v/v) ratio. 20 µL of this total vesicle (0.1 mg/mL) was used to monitor SLB formation. TopFluor-PC fluorescence was detected upon excitation at 488 nm using a fluorescence microscope. Fluorescence from surface-adsorbed vesicles and its subsequent signal changes during vesicle rupture and bilayer formation were monitored to assess SLB formation.

### 1.9 LNPs attachment and Fusion experiment assays on SLB

20 μl of 0.833 µg/ml Liss Rhod PE labelled LNPs was injected over the formulated SLB to monitor attachment and fusion events at pH 7.4. TIRF images (Ti2E Nikon Microscope) were recorded for 300 s at an exposure time of 500 ms and at 2 fps. Thereafter, 40 µl of acetate buffer is added to lower the pH of the medium to 6, and we continued to record TIRF images at 2 fps for 300 seconds. Similarly, the pH was further lowered by adding 40 µl of acetate buffer at pH 5, and TIRF images were recorded at 2 fps for 300 seconds.

Low pH at the interface of LNPs and SLB was confirmed by using a pH-sensitive fluorescein dye that does not exhibit a signal at pH < 6 as shown in our previous work^37^.

### 1.10 Single particle fusion analysis

A home-build single-particle localization and tracking algorithm was used to identify attachment and fusion events from the recorded TIRF videos. The localization algorithm relies on a pixel-intensity threshold and a specified minimum number of neighboring pixels^47^.

The decay of single particle intensity was used to distinguish between the fusion (exponential decay) and desorption events (sharp intensity drop in 1-2 frames). Further, the number of fusion events per frame was calculated.

### 1.11 *Cellular* transfection and time-lapse fluorescence imaging

HEK293T cells (0.05 × 10 cells/well) were seeded in a 24-well plate in DMEM supplemented with 10% FBS and 1% Penicillin–Streptomycin (PenStrep) and incubated at 37°C with 5% CO one day before transfection (addition of mRNA-LNPs). At approximately 60–70% confluency, the cells were washed with 1 mL PBS and transfected with each TopFluor-PC-labeled-LNPs

To monitor time-dependent mCherry expression following LNP-mediated transfection, fluorescence and bright-field images were acquired at the indicated time points using a ZOE Fluorescent Cell Imager (Bio-Rad), equipped with a 12-bit monochrome CMOS camera with a resolution of 5 megapixels and a 20× objective.

For each measurement, the culture plate was removed from the incubator and imaged at room temperature. mCherry fluorescence was detected using the green-excitation/red-emission imaging channel (excitation filter: 540/580 nm; emission filter: 600/620 nm). TopFluor-PC fluorescence from LNPs was detected using the green fluorescence channel, with excitation and emission filters of approximately 480/17 nm and 517/23 nm, respectively. These intermittent imaging at room temperature caused a delay in cellular processes, resulting a delayed protein expression.

For intensity analysis per single cell, fluorescence images from the green and red channels, along with the bright-field image, were processed using home-build MATLAB script with a graphical user interface (See SI). The fluorescence channel image was converted to grayscale, and its intensity was adjusted to improve visualization. Polygons (ROIs) corresponding to each cell were drawn on the images, and a binary mask was generated for each polygon and applied to the green and red channel images to isolate the pixels within each selected region. For each polygon, we calculated the mean pixel intensity for each channel separately.

### 1.12 Flow cytometry

Approximately 0.5 x 10^5^ HEK293T cells were seeded per well in 12-well plates and cultured at 37 °C in a humidified atmosphere containing 5% CO until approximately 70% confluency was reached. The cells were then transfected with different LNP formulations containing 2 µg of mCherry mRNA per well, diluted in complete culture medium supplemented with 10% fetal bovine serum (FBS). Following transfection, the cells were incubated for an additional 24 h under the same culture conditions. Then cells were washed twice with PBS buffer and tyrpsinized using Trypsin-EDTA for 2-3 min followed by the addition of DMEM. Cells were pelleted down by centrifugation at 2000 rpm for 3 min and re-suspended in the PBS buffer prior to flow cytometry analyzed (Partec, cyflow space). The mCherry fluorescence was measured by using 561 nm excitation, and emission was collected through a 600/20 nm bandpass filter. Data was processed using FlowJo with appropriate gating strategies applied to identify the mCherry-positive cell population

### 1.13 Confocal imaging

For these experiment, A549 cells were used because of their higher adherence compared with HEK cells, making them better suited for laser exposure and prolonged live-cell imaging. Cells were seeded at a density of 0.05 × 10 cells per well in 4-well glass-bottom plates (Tarsons) and cultured overnight in complete medium at 37 °C with 5% CO. Cells were washed with PBS and incubated with TopFluor PC–labeled LNPs in PBS for 20 min at 37 °C. Cells were then washed again with PBS, Subsequently, LysoTracker Red DND-99 (stock 1 mM; working concentration 50–100 nM; Invitrogen) was added directly to the wells, and cells were further incubated for 30 min. After incubation, cells were washed with PBS twice and the buffer was replaced with complete medium. After 1 hour cell were again labelled with Hoescht dye for nuclei labelling (working conc. 1μg/ml).

Confocal images were recorded using a Zeiss LSM780 NLO coupled with an Axio Observer inverted microscope at different time points. Images were acquired using a Plan-Apochromat 63×/1.40 NA oil-immersion objective. LNPs labelled with TopFluor-PC and Late endosomes labelled with LysoTracker-Deep-Red were imaged using 488nm Argon ion laser (30mW) and 561nm Solid state laser (20mW) with sequential excitation. Fluorescence emission was detected with a photomultiplier tube (PMT) detector and with a pixel dwell time of 0.79 µs. Depending on image area, frame recording time was 7-23 s. We recorded 20-60 frames which corresponds to a total imaging time of approx. 20 min. All imaging were performed at room temperature.

Colocalization between LNPs and lysosomes was quantified using Pearson’s correlation coefficient (k) in ImageJ (Coloc2 plugin) following background correction^50^ as shown in equation.

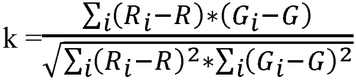

where *R_i_* and *G_i_* refer to the intensity values of the red and green channels, respectively, of *pixel i*, and *R* and *G* refer to the mean intensities of the red and green channels, respectively, across the entire image.

## Supporting Information

The Supporting Information Available: Supporting figures and details of Supporting videos.

Video 1. TIRF video of FP4-LNP fusion in SLB at pH 6, ROI 27.5×27.5μm^2^ showing the initial 11 frames at 1fps. LNPs are labelled with Lis-RhB

Video 2. Live-cell confocal imaging of FP4-LNP showing colocalization with endosomes, ROI 65.89×65.89 μm^2^ of 20 merged-channel frames at 4 fps; total image acquisition time is 690 s. LNPs are labelled with TopFlour-PC (in green) and late endosomes/lysosomes are labelled with Lysotracker (in red)

## Author contribution

The manuscript was written with the contributions of all authors. All authors have approved the final version of the manuscript.

## Acknowledgments

NP acknowledges financial support from the Department of Biotechnology with project number BioE3-mRNA-BT/PR61065/MRNAR/169/8/2025

## Notes

The authors have no competing financial and commercial interests.

## References

(1) Jin, M.; Ang, Y.; Metzloff, A. E.; Mitchell, M. J.; Thatte, A. S. Nanoscale Horizons Lipid Nanoparticles for Engineering next Generation CAR T Cell Immunotherapy. Nanoscale Horizons 2026, 11, 22–36. 10.1039/d5nh00432b.

(2) Akinc, A.; Maier, M. A.; Manoharan, M.; Fitzgerald, K.; Jayaraman, M.; Barros, S.; Ansell, S.; Du, X.; Hope, M. J.; Madden, T. D.; Mui, B. L.; Semple, S. C.; Tam, Y. K.; Ciufolini, M.; Witzigmann, D.; Kulkarni, J. A.; Meel, R. Van Der; Cullis, P. R. The Onpattro Story and the Clinical Translation of Nanomedicines Containing Nucleic Acid-Based Drugs. Nat. Nanotechnol. 2019, 14, 1084–1087. 10.1038/s41565-019-0591-y.

(3) Felgner, P. L. The 60-Year Evolution of Lipid Nanoparticles for Nucleic Acid Delivery. Nat. Rev. Drug Discov. 2024, 23, 709–722. 10.1038/s41573-024-00977-6.

(4) Shevelev, A.; Pozdniakova, N.; Generalov, E. SiRNA Therapeutics for the Treatment of Hereditary Diseases and Other Conditions: A Review. Int. J. Mol. Sci. 2025, 26, 1–20.

(5) Kon, E.; Ad-el, N.; Hazan-halevy, I.; Stotsky-oterin, L.; Peer, D. Targeting Cancer with MRNA – Lipid Nanoparticles: Key Considerations and Future Prospects. Nat. Rev. Clin. Oncol. 2023, 20, 739–754. 10.1038/s41571-023-00811-9.

(6) https://ourworldindata.org/grapher/covid-vaccine-doses-by-manufacturer.

(7) Pfizer-BioNTech COVID-19 Vaccine COMIRNATY® Receives Full U.S. FDA Approval for Individuals 16 Years and Older. https://www.pfizer.com/news/press-release/press-release-detail/pfizer-biontech-covid-19-vaccine-comirnatyr-receives-full.

(8) https://feeds.issuerdirect.com/news-release.html?newsid=6933586831574780&symbol=MRNA.

(9) Assessment Report:Common Name: COVID-19 MRNA Vaccine (Nucleoside-Modified); 2023; Vol. 31.

(10) Cheng, Q.; Wei, T.; Farbiak, L.; Johnson, L. T.; Dilliard, S. A.; Siegwart, D. J. Selective Organ Targeting (SORT) Nanoparticles for Tissue-Specific MRNA Delivery and CRISPR–Cas Gene Editing. Nat. Nanotechnol. 2020, 15 (4), 313–320. 10.1038/s41565-020-0669-6.

(11) Suzuki, Y.; Ishihara, H. Difference in the Lipid Nanoparticle Technology Employed in Three Approved SiRNA (Patisiran) and MRNA (COVID-19 Vaccine) Drugs. Drug Metab. Pharmacokinet. 2021, 41, 100424–100432. 10.1016/j.dmpk.2021.100424.

(12) Gilleron, J.; Querbes, W.; Zeigerer, A.; Borodovsky, A.; Marsico, G.; Schubert, U.; Manygoats, K.; Seifert, S.; Andree, C.; Stöter, M.; Epstein-Barash, H.; Zhang, L.; Koteliansky, V.; Fitzgerald, K.; Fava, E.; Bickle, M.; Kalaidzidis, Y.; Akinc, A.; Maier, M.; Zerial, M. Image-Based Analysis of Lipid Nanoparticle-Mediated SiRNA Delivery, Intracellular Trafficking and Endosomal Escape. Nat. Biotechnol. 2013, 31 (7), 638–646. 10.1038/nbt.2612.

(13) Wittrup, A.; Ai, A.; Liu, X.; Hamar, P.; Trifonova, R.; Charisse, K.; Manoharan, M.; Kirchhausen, T.; Lieberman, J. Visualizing Lipid-Formulated SiRNA Release from Endosomes and Target Gene Knockdown. Nat. Biotechnol. 2015, 33 (8), 870–876. 10.1038/nbt.3298.

(14) Kim, J.; Eygeris, Y.; Ryals, R. C.; Jozić, A.; Sahay, G. Strategies for Non-Viral Vectors Targeting Organs beyond the Liver. Nat. Nanotechnol. 2024, 19, 428–447. 10.1038/s41565-023-01563-4.

(15) Billingsley, M. M.; Singh, N.; Ravikumar, P.; Zhang, R.; June, C. H.; Mitchell, M. J. Ionizable Lipid Nanoparticle-Mediated MRNA Delivery for Human. Nano Lett. 2020, 20, 1578–1589. 10.1021/acs.nanolett.9b04246.

(16) Li, B.; Manan, R. S.; Liang, S.; Gordon, A.; Jiang, A.; Varley, A.; Gao, G. Combinatorial Design of Nanoparticles for Pulmonary MRNA Delivery and Genome Editing. Nat. Biotechnol. 2023, 41, 1410–1415. 10.1038/s41587-023-01679-x.

(17) Song, D.; Zhao, Y.; Wang, Z.; Xu, Q. Tuning Lipid Nanoparticles for RNA Delivery to Extrahepatic Organs. Adv. Mater. 2024, 2401445, 1–11. 10.1002/adma.202401445.

(18) Lokugamage, M. P.; Vanover, D.; Beyersdorf, J.; Hatit, M. Z. C.; Rotolo, L.; Echeverri, E. S.; Peck, H. E.; Ni, H.; Yoon, J.; Kim, Y.; Santangelo, P. J.; Dahlman, J. E. Optimization of Lipid Nanoparticles for the Delivery of Nebulized Therapeutic MRNA to the Lungs. *Nat*. Biomed. Eng. 2021, 5, 1059–1068. 10.1038/s41551-021-00786-x.

(19) Carucci, C.; Philipp, J.; Müller, J. A.; Sudarsan, A.; Kostyurina, E.; Blanchet, C. E.; Schwierz, N.; Parsons, D. F.; Salis, A.; Rädler, J. O. Buffer Specificity of Ionizable Lipid Nanoparticle Transfection Efficiency and Bulk Phase Transition. ACS Nano 2025, 19, 10829–10840. 10.1021/acsnano.4c14098.

(20) Reimhult, E.; Höök, F.; Kasemo, B. Intact Vesicle Adsorption and Supported Biomembrane Formation from Vesicles in Solution: Influence of Surface Chemistry, Vesicle Size, Temperature, and Osmotic Pressure. Langmuir 2003, 19 (5), 1681–1691. 10.1021/la0263920.

(21) Han, E. L.; Tang, S.; Kim, D.; Murray, A. M.; Swingle, K. L.; Hamilton, A. G.; Mrksich, K.; Padilla, M. S.; Palanki, R.; Li, J. J.; Mitchell, M. J. Peptide-Functionalized Lipid Nanoparticles for Targeted Systemic MRNA Delivery to the Brain. Nano Lett. 2024. 10.1021/acs.nanolett.4c05186.

(22) Herrera-barrera, M.; Ryals, R. C.; Gautam, M.; Jozic, A.; Landry, M.; Korzun, T.; Gupta, M.; Acosta, C.; Stoddard, J.; Reynaga, R.; Tschetter, W.; Jacomino, N.; Taratula, O.; Sun, C.; Lauer, A. K.; Neuringer, M.; Sahay, G. Peptide-Guided Lipid Nanoparticles Deliver MRNA to the Neural Retina of Rodents and Nonhuman Primates. Sci. Adv. 2023, 4623, 1–17. 10.1126/sciadv.add4623.

(23) Karagiannis, E. D.; Urbanska, A. M.; Sahay, G.; Pelet, J. M. Rational Design of a Biomimetic Cell Penetrating Peptide Library. ACS Nano 2013, 7 (10), 8616–8626.

(24) Cao, D.; Hou, X.; Wang, C.; Wang, S.; Liu, Z.; Tian, M. Lipid Nanoparticles for MRNA Delivery in Brain via Systemic Administration. Sci. Adv. 2025, 0730 (11), 1–14. 10.1126/sciadv.adw0730.

(25) Meng, Y.; Luo, Z. Fusion Peptide-Incorporated Lipid Nanoparticles Boost Endosomal Escape and Enhance Cytosolic MRNA Delivery. Adv. Mater. 2026, 38, 1–14. 10.1002/adma.202515130.

(26) Negi, G.; Sharma, A.; Dey, M.; Dhanawat, G.; Parveen, N. Membrane Attachment and Fusion of HIV-1, Influenza A, and SARS-CoV-2: Resolving the Mechanisms with Biophysical Methods; Springer Berlin Heidelberg, 2022; Vol. 14. 10.1007/s12551-022-00999-7.

(27) Floyd, D. L.; Ragains, J. R.; Skehel, J. J.; Harrison, S. C.; Van Oijen, A. M. Single-Particle Kinetics of Influenza Virus Membrane Fusion. Proc. Natl. Acad. Sci. U. S. A. 2008, 105 (40), 15382–15387. 10.1073/pnas.0807771105.

(28) Liu, K. N.; Boxer, S. G. Single-Virus Content-Mixing Assay Reveals Cholesterol-Enhanced Influenza Membrane Fusion Efficiency. Biophys. J. 2021, 120 (21), 4832–4841. 10.1016/j.bpj.2021.09.023.

(29) Santamaria, A.; Batchu, K. C.; Matsarskaia, O.; Prévost, S. F.; Russo, D.; Natali, F.; Tilo Seydel, Ingo Hoffmann, Valérie Laux, Michael Haertlein, Tamim A. Darwish, R. A. R.; Corucci, G.; Fragneto, G.; Maestro, A.; Zaccai, N.R.. Strikingly Different Roles of SARS-CoV 2 Fusion Peptides Uncovered by Neutron Scattering. JACS 2022, 144, 2968–2979.

(30) Kristensen, M.; Birch, D.; Nielsen, H. M. Applications and Challenges for Use of Cell-Penetrating Peptides as Delivery Vectors for Peptide and Protein Cargos. Int. J. Mol. Sci. 2016, 17, 185–202. 10.3390/ijms17020185.

(31) Patel, S.; Ashwanikumar, N.; Robinson, E.; Xia, Y.; Mihai, C.; Griffith, J. P.; Hou, S.; Esposito, A. A.; Ketova, T.; Welsher, K.; Joyal, J. L.; Almarsson, Ö.; Sahay, G. Naturally-Occurring Cholesterol Analogues in Lipid Nanoparticles Induce Polymorphic Shape and Enhance Intracellular Delivery of MRNA. Nat. Commun. 2020, 11 (1), 1–13. 10.1038/s41467-020-14527-2.

(32) Philipp, J.; Dabkowska, A.; Reiser, A.; Frank, K. R. K.; Brummer, C.; Nickel, B.; Blanchet, C. E.; Sudarsan, A.; Ibrahim, M.; Johansson, S.; Skantze, P.; Skantze, U.; Östman, S.; Johansson, M.; Henderson, N.; Elvevold, K.; Smedsrød, B.; Schwierz, N.; Lindfors, L.; Rädler, J. O. PH Dependent Structural Transitions in Cationic Ionizable Lipid Mesophases Are Critical for Lipid Nanoparticle Function. PNAS 2023, 120, 1–12. 10.1073/pnas.

(33) Philipp, J.; Dabkowskab, A.; Reisera, A.; Franka, K.; Krzysztońa, R.; Brummera, C.; Nickela, B.; Blanchetc, C. E.; Sudarsand, A.; Ibrahimd, M.; Johanssonb, S.; Skantzeb, P.; Skantzeb, U.; Östmane, S.; Johanssone, M.; Hendersonf, N.; Elvevoldg, K.; Smedsrødh, B.; Schwierzd, N.; Lindforsb, L.; Rädlera, and J. O. PH-Dependent Structural Transitions in Cationic Ionizable Lipid Mesophases Are Critical for Lipid Nanoparticle Function. Proc. Natl. Acad. Sci. 2023, 120, e2310491120. 10.1073/pnas.

(34) Philipp, J.; Sudarsan, A.; Kostyurina, E.; Meklesh, V.; Berglund, M.; Rappolt, M.; Westergren, J.; Lindfors, L.; Schwierz, N.; Rädler, J. O. Combining SAXS Analysis and MD Simulation to Determine Structure and Hydration of Ionizable Lipid Hexagonal Phases. Soft Matter 2025, 21 (41), 8049–8059. 10.1039/d5sm00666j.

(35) Artetaa, M. Y.; Kjellmana, T.; Bartesaghib, S.; Wallinb, S.; Wua, X.; Kvistc, A. J.; Dabkowskaa, A.; Székelyd, N.; Radulescud, A.; Bergenholtze, J.; Lindforsa, L. Successful Reprogramming of Cellular Protein Production through MRNA Delivered by Functionalized Lipid Nanoparticles. PNAS 2018, 115, 3351–3360. 10.1073/pnas.1720542115.

(36) Hou, X.; Zaks, T.; Langer, R.; Dong, Y. Lipid Nanoparticles for MRNA Delivery. Nat. Rev. Mater. 2021, 6 (12), 1078–1094. 10.1038/s41578-021-00358-0.

(37) Sharma, A.; Khushika; Chaudhary, M.; Jana, P. K.; Parveen, N. Helper Lipids Accelerate the Mass Transfer of Cationic Lipid Nanoparticles Resulting in an Efficient Gene Delivery. Nanoscale 2026, 18 (3), 1420–1432. 10.1039/d5nr03142g.

(38) Joardar, A.; Pattnaik, G. P.; Chakraborty, H. Mechanism of Membrane Fusion: Interplay of Lipid and Peptide. J. Membr. Biol. 2022, 255 (2–3), 211–224. 10.1007/s00232-022-00233-1.

(39) Dyett, B. P.; Strachan, J.; Drummond, C. J.; Conn, C. E. Fusion Dynamics of Cubosome Nanocarriers with Model Cell Membranes. Nat. Commun. No. 2019. 10.1038/s41467-019-12508-8.

(40) Aliakbarinodehi, N.; Gallud, A.; Mapar, M.; Wesén, E.; Heydari, S.; Jing, Y.; Emilsson, G.; Liu, K.; Sabirsh, A.; Zhdanov, V. P.; Lindfors, L.; Esbjörner, E. K.; Höök, F. Interaction Kinetics of Individual MRNA-Containing Lipid Nanoparticles with an Endosomal Membrane Mimic: Dependence on PH, Protein Corona Formation, and Lipoprotein Depletion. ACS Nano 2022, 16 (12), 20163–20173. 10.1021/acsnano.2c04829.

(41) Zheng, L.; Bandara, S. R.; Tan, Z.; Leal, C. Lipid Nanoparticle Topology Regulates Endosomal Escape and Delivery of RNA to the Cytoplasm. Proc. Natl. Acad. Sci. U. S. A. 2023, 120 (27), 1–10. 10.1073/pnas.2301067120.

(42) Nujoom, N.; Suresh, P.; Biswas, L.; Koyakutty, M.; Nair, S. V. PEGylated Nano Lipopolyplexes with Synergistic Lipid Combinations Demonstrate High-Efficiency Nonviral Cellular Delivery of CRISPR/Cas9 Plasmids. ACS Appl. Polym. Mater. 2026, 8, 7995–8005. 10.1021/acsapm.6c00234.

(43) Thorsteinsson, K.; Olsén, E.; Schmidt, E.; Pace, H.; Bally, M. FRET-Based Assay for the Quantification of Extracellular Vesicles and Other Vesicles of Complex Composition. Anal. Chem. 2020, 92 (23), 15336–15343. 10.1021/acs.analchem.0c02271.

(44) Hochreiter, B.; Kunze, M.; Moser, B.; Schmid, J. A. Advanced FRET Normalization Allows Quantitative Analysis of Protein Interactions Including Stoichiometries and Relative Affinities in Living Cells. Sci. Rep. 2019, 9 (1), 1–16. 10.1038/s41598-019-44650-0.

(45) Scott, H. L.; Baker, J. R.; Frederick, A. J.; Kennison, K. B.; Mendes, K.; Heberle, F. A. FRET from Phase-Separated Vesicles: An Analytical Solution for a Spherical Geometry. Chem. Phys. Lipids 2020, 233 (September), 104982. 10.1016/j.chemphyslip.2020.104982.

(46) Ghatak;, C.; Rao;, V. G.; Pramanik;, R.; Sarkar;, S.; Sarkar, N. The Effect of Membrane Fluidity on FRET Parameters: An Energy Transfer Study inside Small Unilamellar Vesicle. PCCP 2011, 9, 3711–3720.

(47) Bera;, N.; Layek;, S.; Pramanik;, S.; Nandi;, P. K.; Hazra;, R.; Sarkar, N. Ultrafast Dynamics of the Medicinal Pigment Curcumin inside the Imidazolium Surface Active Ionic Liquid Containing Giant Vesicles and White Light Generation via Triple-FRET Technique. Langmuir 2023, 33, 11653–11663.

(48) Epand, R. M. Fusion Peptides and the Mechanism of Viral Fusion. BBA 2003, 1614, 116–121. 10.1016/S0005-2736(03)00169-X.

(49) Epand, R. M. Lipid Polymorphism and Protein Lipid Interactions. BBA 1998, 1376, 353– 368.

(50) Kenneth W Dunn 1, Malgorzata M Kamocka 1, J. H. M. A Practical Guide to Evaluating Colocalization in Biological Microscopy. Am J Physiol Cell Physiol 2011, 4, 723–742.

