## Supporting information for "Virus Fusion Peptide-Conjugated LNPs Enhance mRNA Delivery by Reducing Endosomal Degradation"

**^1^ Affiliation: Department of Chemistry, Indian Institute of Technology Kanpur, Kanpur, Uttar Pradesh**

**^¥^ Present Address: Faculty of Physics, Ludwig-Maximilians University, 80539 Munich, Germany**

**^#^ Equal Contribution**

*** Corresponding author**

**1. Supporting Figures**

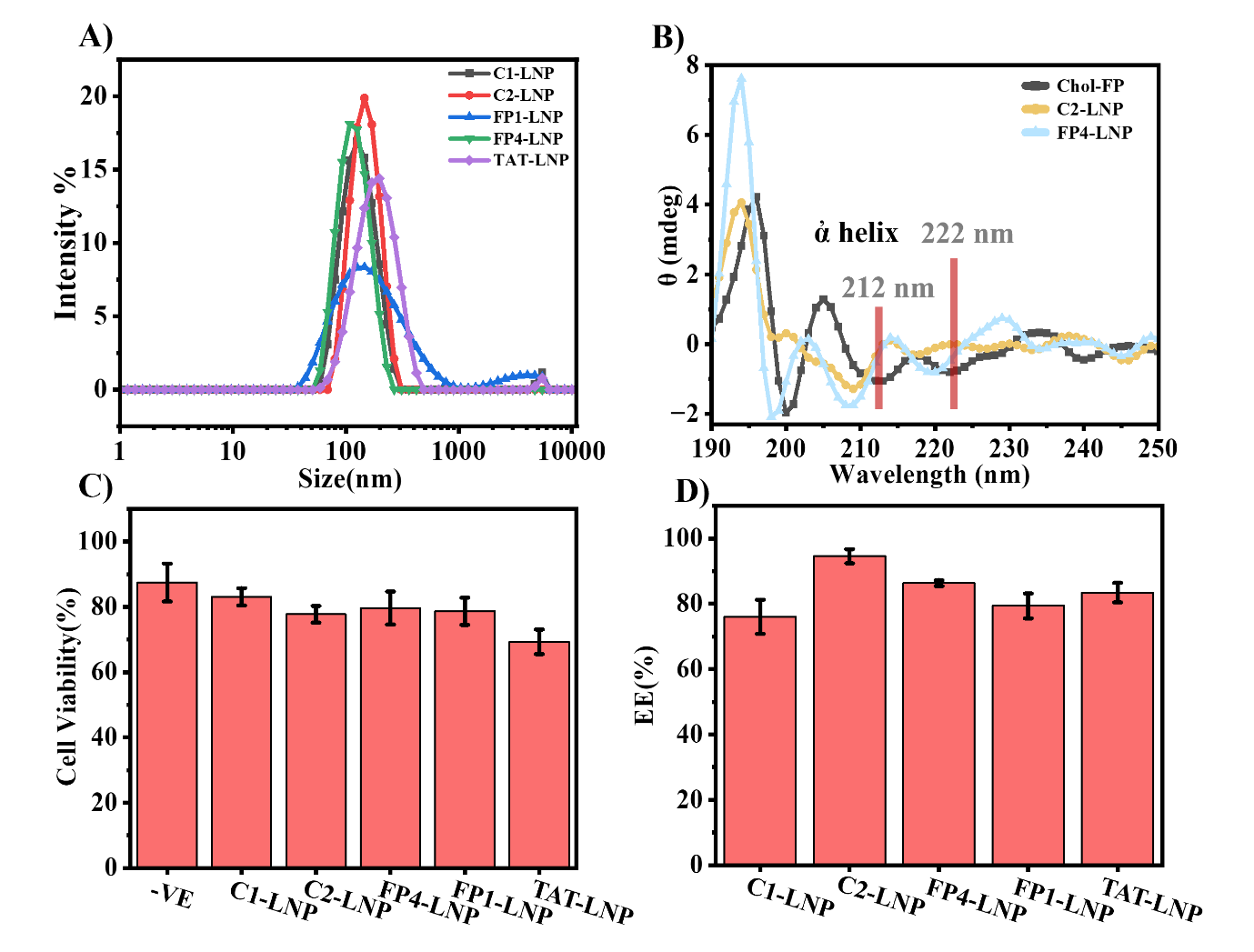

**Figure S1:** A) Hydrodynamic diameter of the different LNP formulations measured by dynamic light scattering (DLS). (B) CD-spectroscopy spectra of the LNP formulations showing characteristic peptide peaks at approximately 212 and 222 nm, indicating conformation of peptides, (C) Cell viability of the LNP formulations measured by MTT assay (D) Encapsulation Efficiency of LNP measured by Ribogreen Assay. Data are presented as mean ± SD (n = 3).

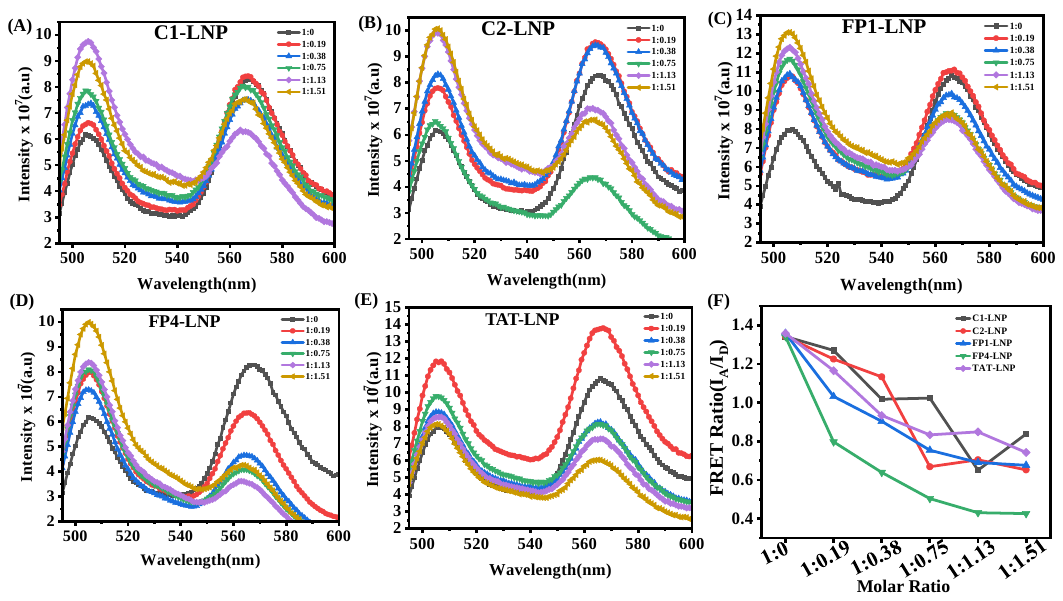

**Figure S2:** (A) Fluorescence spectra of FRET POPS vesicles upon mixing with C1-LNP (non-fluorescent) at different mol% ratio (as indicated in legend) similarly (B) for C2-LNP, (C) for FP1-LNP, (D) for FP4-LNP and (E) for TAT-LNP (F) FRET ratio (I_A_/I_D_) upon mixing with different LNPs at 1:1.51 molar ratio (POPS:DOTAP). The I_A_/I_D_ attained from the peak maxima of the recorded fluorescence spectra, similarly % lipid mixing (at 1:1.51 mol/mol %) for different LNP compositions.

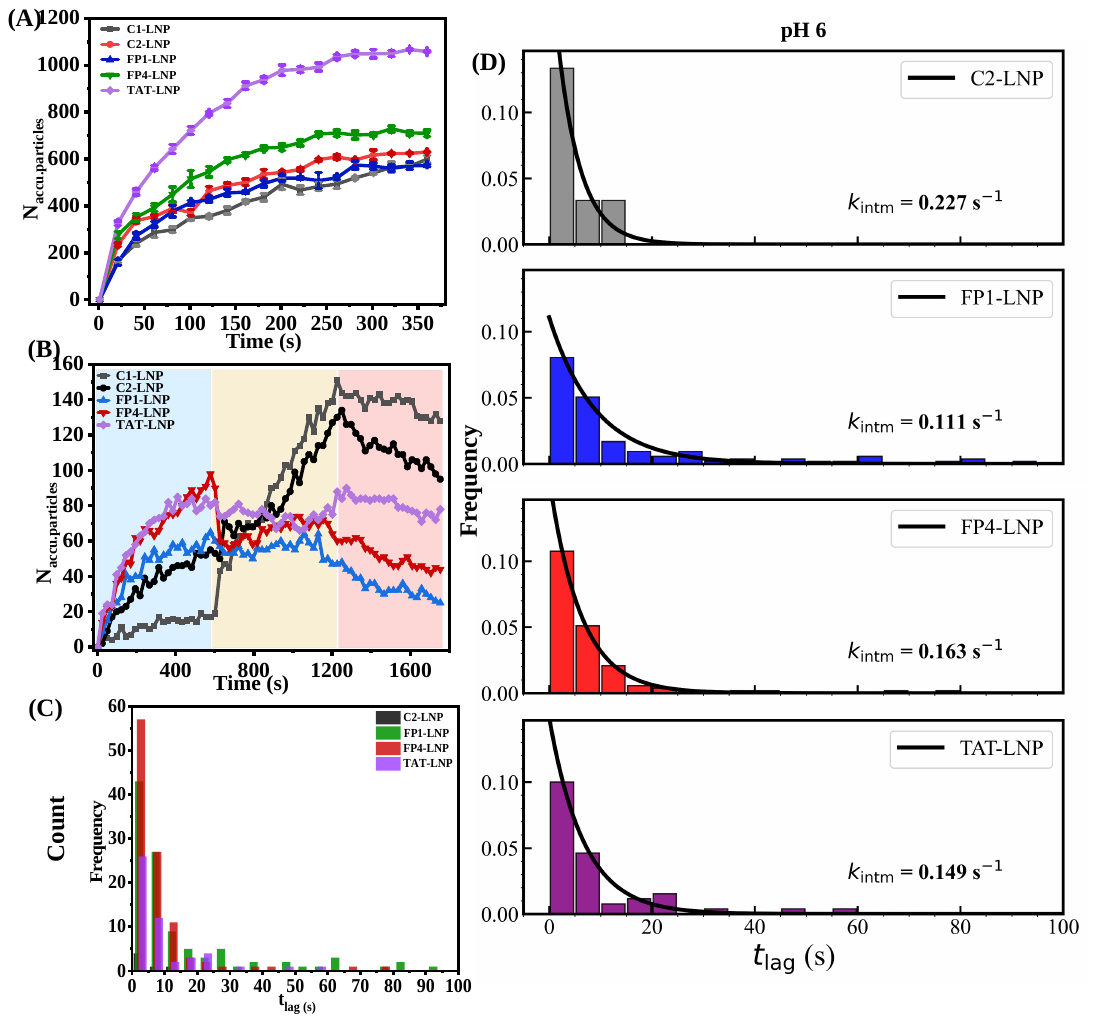

**Figure S3:** (A) Temporal changes in the accumulated number of LNPs, N_accu.particles_ on SLBs at pH 7.4, on cover glass, similarly (B) Temporal changes in the accumulated number of LNPs, N_accu.particles_ on SLBs at pH 7.4, 6 and 5 on SLB and (C) Absolute distribution of count of LNPs vs *t_lag_* and (D) Relative Distribution of lag time,*t*_lag_ including the respective Gamma distribution of the indicated LNPs at pH 6.

Lag-time, ***t_lag_*** refers to the time interval between the attachment of particles—determined from particle localization—and the onset of intensity decay that signals the beginning of fusion. The probability density histograms *P* (*t*) of the lag time were computed.

We used *P(t)* $\boldsymbol{=}\frac{\text{k}\text{intm}\text{N }\text{t}\text{N-1}}{\text{Γ}\boldsymbol{(N)}}e^{-\text{k}\text{intm}t}$ function (Gamma distribution) to fit the lag time data. The fitting is optimized using non-linear least squares fitting while keeping *N* fixed. Fittings were performed for *N* = 1 to 10 and the best fit was attained at *N*=1

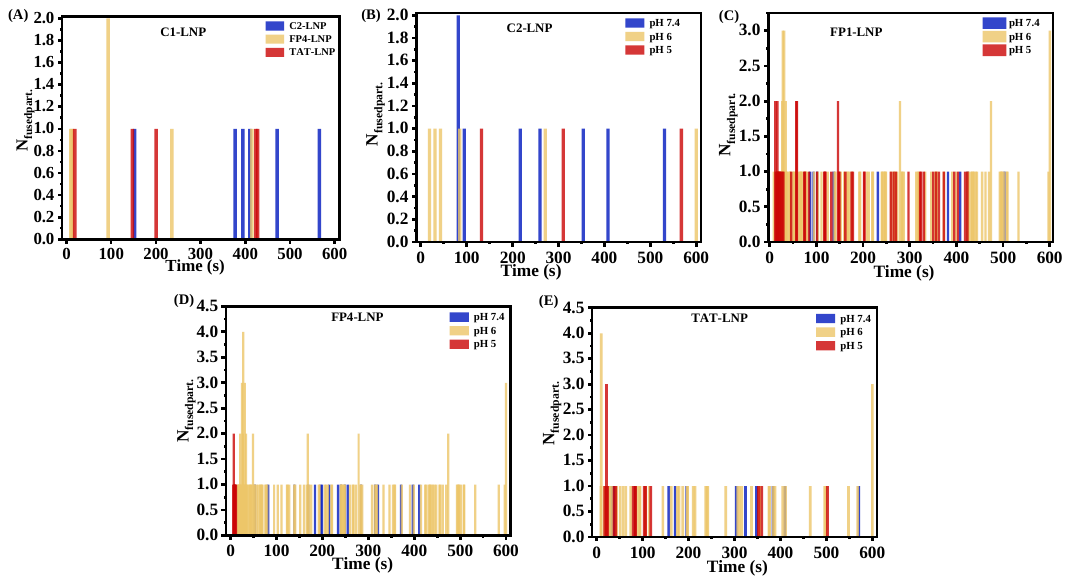

**Figure S4:** (A) Number of fused (N_fused.part_) particles per frame for C1, (B) for C2, (C) for FP1, (D) for FP4 and (E) for TAT-LNP at pH 6.

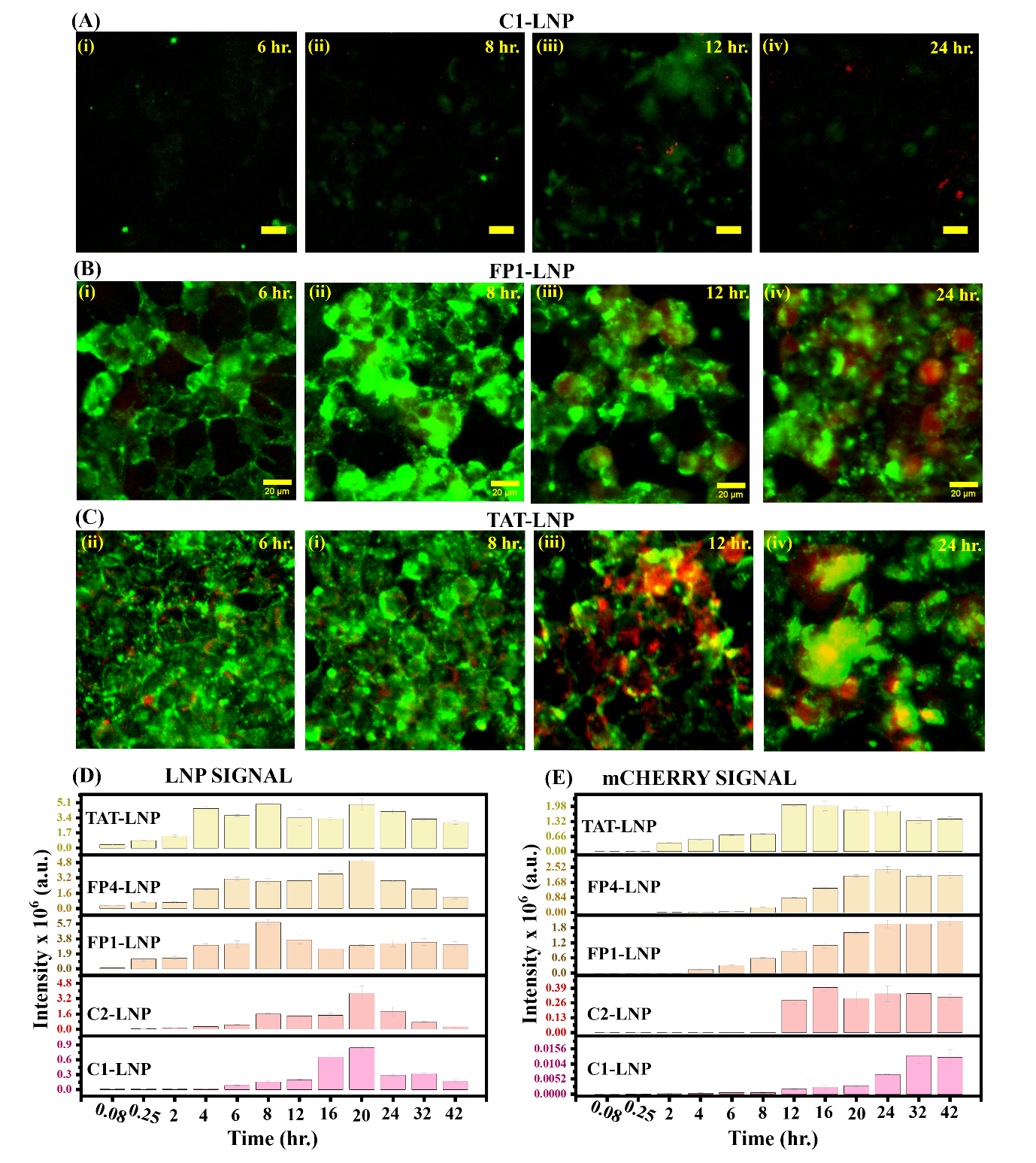

**Figure S5:** (A) Protein expression kinetics of C2-LNPs in HEK293T cells. (i–iv) Time-lapse fluorescence micrographs of TopFluor-PC-labelled C1-LNPs (green) following cellular incubation. Corresponding mCherry protein expression (red) and merged images showing the spatial distribution of LNPs and expressed protein are presented alongside. (v) Quantitative analysis of the relative fluorescence intensities of the same region of interest (ROI) in the green (LNP) and red (mCherry) channels as a function of time, similarly (B) and (C) shows the absolute LNP and mcherry signal intensity for different LNPs with respect to different time respectively.

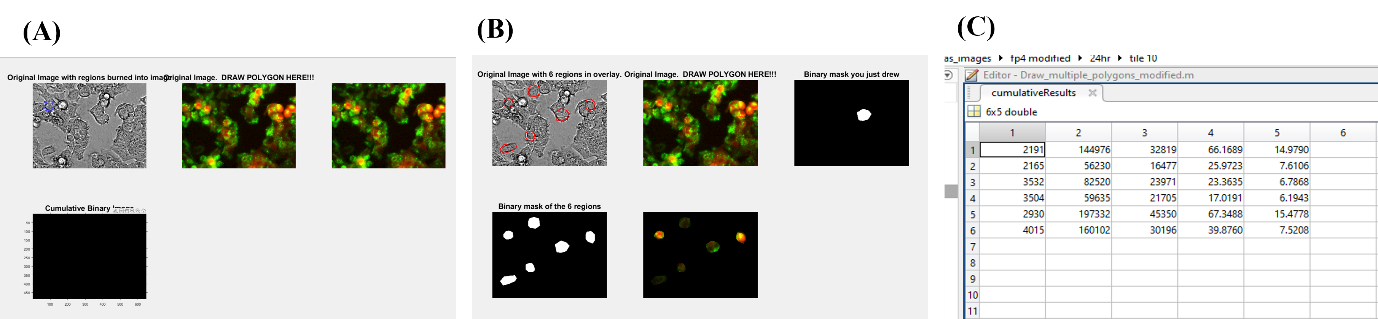
**Figure S6:** MATLAB-based single-cell ROI selection and fluorescence intensity analysis.

Screenshots A and B illustrate the workflow for single-cell fluorescence intensity quantification (Data of Figure 4, wide-field images), implemented using a custom MATLAB script. Regions of interest (ROIs) were manually selected by drawing polygonal boundaries around individual cells in the bright-field image. These ROIs were then transferred and overlaid onto the corresponding merged fluorescence channel image to ensure spatial correspondence between the selected cells and fluorescence signals. For each selected ROI, a binary mask was generated to isolate the relevant cellular regions for quantitative analysis. The MATLAB script calculated the fluorescence intensity within each ROI for both green and red channels. In the resulting data table (C), columns 2 and 3 show the total integrated pixel intensities of the green and red channels, respectively, while columns 4 and 5 show the corresponding average pixel intensities. This workflow enables quantitative comparison of fluorescence signals at the single-cell level**.**

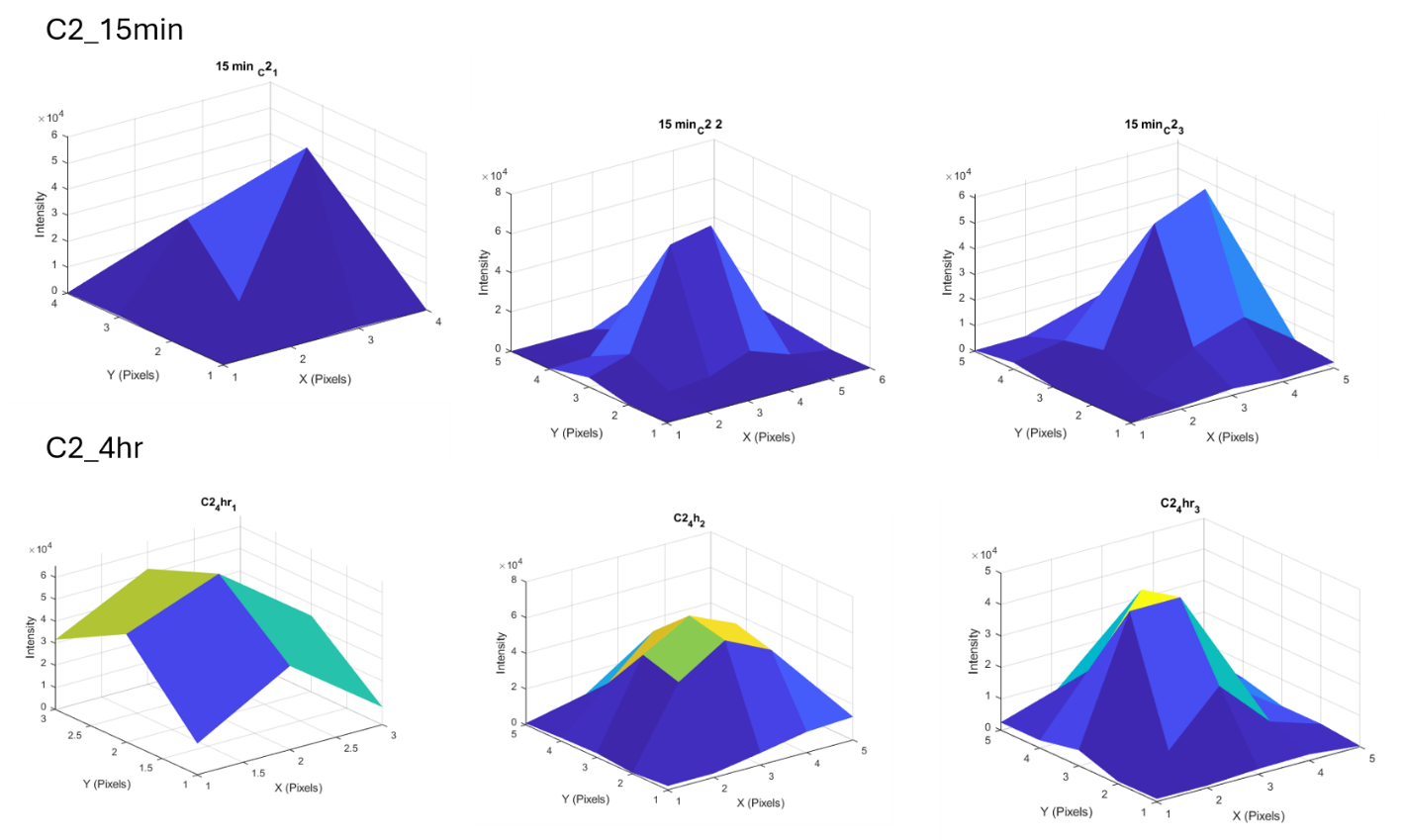

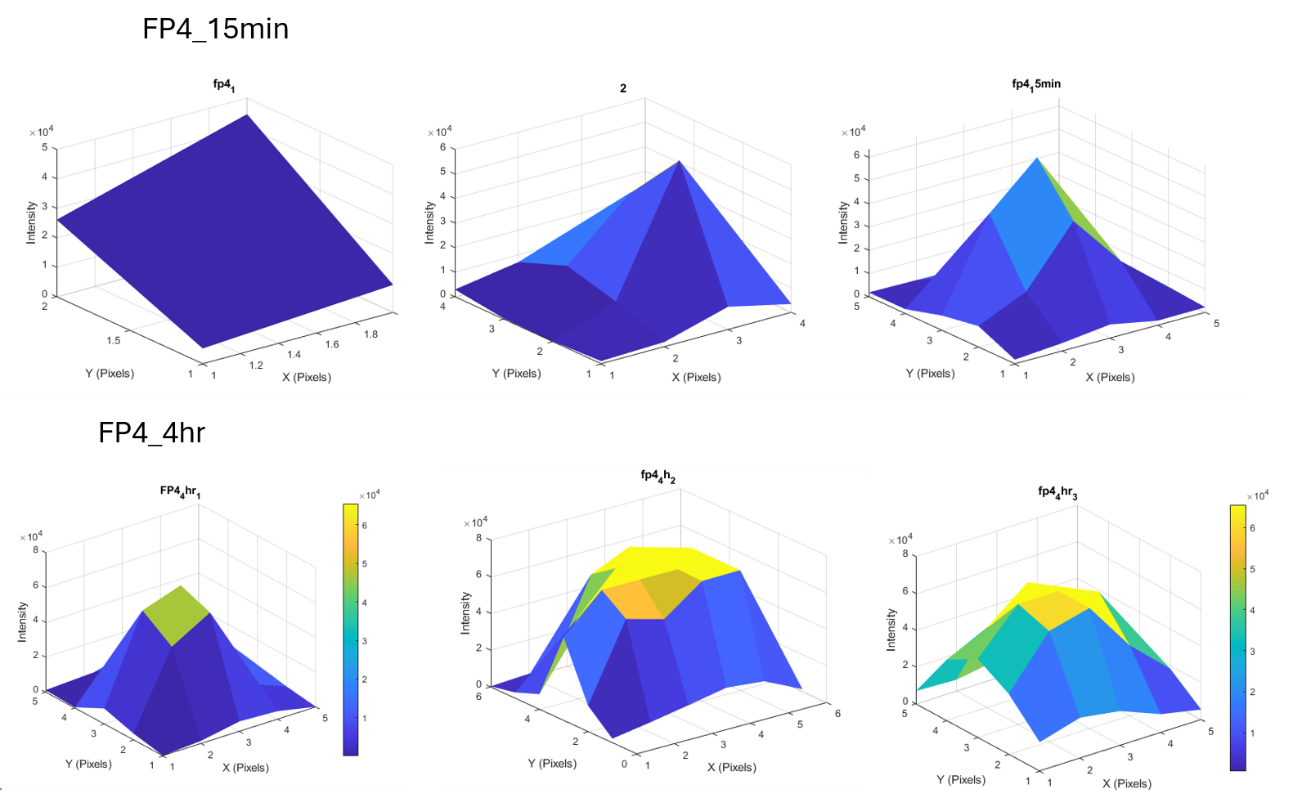

**Figure S6:** Intensity profile of C2- and FP4-particle on cell surface (at 15 min) and inside the cells (at 4 hr) as per confocal images of Figure 5.
